# SCAI sustains the viability of BRCA2-deficient cells via regulation of MMEJ and ssDNA accumulation

**DOI:** 10.64898/2026.12.15.773656

**Authors:** Jodiene Johnson, Hiroshi Tsuchida, Chloe Unterseher, Kristian A. Choate, Richard O. Adeyemi

**Affiliations:** Basic Sciences Division, Fred Hutchinson Cancer Center, Seattle, WA 98109; Molecular and Cellular Biology Graduate Program, University of Washington, Seattle WA 98195; Department of Biochemistry, University of Washington, Seattle WA 98195

**Author notes:** Corresponding author: Richard Adeyemi, D.V.M., Ph.D., Basic Sciences Division, Fred Hutchinson Cancer Center, 1100 Fairview Ave, Mail Stop A1-162, Seattle, WA 98109, U.S.A.

## Abstract

Mutations in BRCA2, a key homologous recombination (HR) gene, are associated with an elevated risk of developing breast, ovarian, prostate and pancreatic cancers. HR-deficient cancers often rely on alternative pathways to repair replication-associated lesions and ensure survival. Here we show that BRCA2-deficient cells rely on SCAI for survival across multiple cellular contexts. A similar dependency was observed following loss of the BRCA2 interaction partner PALB2, but surprisingly, not following BRCA1 loss. BRCA2-deficient cells accumulated SCAI protein both in whole-cell lysates and on chromatin despite reduced SCAI transcript levels. Combined loss of BRCA2 and SCAI exacerbated nascent strand degradation, single-stranded DNA (ssDNA) accumulation and DNA breakage and was accompanied by chromatin bridges, micronuclei and chromosome aberrations. Depletion of PRIMPOL suppressed the increase in RPA phosphorylation observed upon SCAI loss in BRCA2-deficient cells. An HR-proficient BRCA2 mutant defective in fork protection failed to restore survival to the same extent as wild-type BRCA2, implicating replication-associated functions of BRCA2 in this dependency. Combined depletion of SCAI and BRCA2 also increased microhomology-mediated end joining (MMEJ) reporter activity. Together, our findings identify SCAI as a selective vulnerability of BRCA2- and PALB2-deficient cells and implicate the control of replication-associated DNA damage in this synthetic lethal interaction.

## INTRODUCTION

Homologous recombination (HR) deficiency, particularly due to loss of BRCA1/2 proteins, is associated with an increased risk of developing breast, ovarian, prostate and other cancers (Li et al., 2022). DNA double-strand breaks (DSBs) formed in S phase are often repaired using HR when end resection factors and the availability of a homologous template tilt repair choices towards this more accurate pathway (Escribano-Díaz et al., 2013). A major advance in targeting HR-deficient cancers came from the discovery that these mutant cancer cells are highly sensitive to poly(ADP-ribose) polymerase inhibitors (PARPi), which trap PARP on DNA, creating lesions that depend on HR for accurate repair (Murai et al., 2012). This vulnerability established a foundation for synthetic lethality as a cancer therapeutic strategy (Bryant et al., 2005; Farmer et al., 2005). Nevertheless, acquired resistance has limited the clinical utility of these therapies, creating a need for additional approaches or combination therapies (Edwards et al., 2008; Waks et al., 2020).

BRCA2, in addition to its roles in HR, functions during replication stress to protect stalled forks. Replication fork stalling, which can occur due to a myriad of factors ranging from nucleotide depletion to damaged DNA, often leads to fork reversal through the action of multiple fork remodeling enzymes (Cortez, 2019; Neelsen & Lopes, 2015). While replication fork reversal can be a protective response to replication stress, reversed forks become susceptible to nucleolytic degradation if they are not adequately protected (Berti et al., 2020; Schlacher et al., 2011). At reversed forks, BRCA2 stabilizes RAD51 through its C-terminal RAD51-binding domain, limiting nuclease activity (Longo et al., 2025; Schlacher et al., 2011). This function has been shown to be genetically separable from its roles in HR, where it promotes RAD51 loading through its multiple BRC motifs (Carreira et al., 2009; Schlacher et al., 2011). RAD51 stabilization protects against resection by nucleases such as MRE11 and limits fork cleavage (Halder et al., 2022; Lemaçon et al., 2017; Longo et al., 2025). In addition to fork protection functions, BRCA deficiency and resultant PARP inhibitor sensitivity have also been linked to the accumulation and persistence of single-stranded DNA (ssDNA) gaps, broadening the spectrum of replication abnormalities that may contribute to cellular vulnerability (Cong et al., 2021; Panzarino et al., 2021).

Due to its varied roles, survival in BRCA2-deficient contexts often depends on factors that prevent damage, support alternative repair, or constrain the processing of replication intermediates (Adeyemi et al., 2021; Ceccaldi et al., 2015). Among these, microhomology-mediated end joining (MMEJ), a form of alternative end joining (alt-EJ), functions as a compensatory repair pathway that promotes cell survival when HR is compromised (Ceccaldi et al., 2015; Sfeir & Symington, 2015). MMEJ typically functions as a backup pathway and is regulated across the cell cycle. BRCA2 and RAD52 can restrain premature MMEJ, whereas RHINO and PLK1 promote repair in mitosis (Brambati et al., 2023; Gelot et al., 2023; Llorens-Agost et al., 2021). DNA polymerase theta (POLθ), encoded by *POLQ*, promotes MMEJ by facilitating microhomology annealing and extending aligned DNA ends before ligation (Kent et al., 2015; Mateos-Gomez et al., 2015). MMEJ can produce insertions, deletions, translocations, and other chromosomal rearrangements (Mateos-Gomez et al., 2015; Sfeir & Symington, 2015), making regulation of its usage important for genome stability.

Suppressor of cancer cell invasion (SCAI), which was originally identified as a transcriptional regulator that suppresses cancer cell invasion (Brandt et al., 2009), has emerged as a key factor with multiple roles in genome maintenance and the cellular response to DNA damage. Early studies identified SCAI as a 53BP1-associated repair factor and implicated it in regulating RIF1-dependent repair pathway choice (Hansen et al., 2016; Isobe et al., 2017). We subsequently identified the SCAI–REV3 Protexin complex, which we showed limits excessive EXO1-dependent resection at stalled forks (Adeyemi et al., 2021). We and others have also shown that SCAI limits the accumulation of single-stranded DNA following replication stress (Adeyemi et al., 2021; Lemay et al., 2022), with additional studies linking SCAI to repair pathway choice following replication-associated DNA damage (Schubert et al., 2022). In contrast to BRCA2, which preserves fork stability primarily through direct engagement with and stabilization of RAD51 filaments (Schlacher et al., 2011), SCAI promotes fork protection by restricting excessive nuclease activity (Adeyemi et al., 2021; Lemay et al., 2022). These prior findings suggested that SCAI and BRCA2 might participate in parallel pathways of genome maintenance.

Here we demonstrate that SCAI loss selectively compromises survival in BRCA2-deficient cells across multiple cellular contexts. This dependency extended to PALB2 depletion, whereas we did not observe a comparable dependency following BRCA1 loss. Combined SCAI and BRCA2 deficiency led to increased chromatin bridges, micronuclei and chromosome aberrations. Our findings suggest that defective HR alone does not explain the synthetic lethal interaction. Combined loss of SCAI and BRCA2 exacerbated replication fork degradation and ssDNA accumulation, and depletion of PRIMPOL suppressed the accompanying increase in RPA phosphorylation. We also observed a marked increase in MMEJ reporter activity upon combined SCAI and BRCA2 depletion and elevated DNA damage signaling upon POLθ inhibition in BRCA2-deficient cells. These results provide a rationale for investigating SCAI as a therapeutic target in BRCA2- and PALB2-deficient cancers.

## RESULTS

### BRCA2-deficient cells depend on SCAI for survival

We previously generated SCAI-knockout U2OS cells using CRISPR/Cas9 (Adeyemi et al., 2021). While SCAI loss alone did not compromise survival, BRCA2 depletion markedly reduced colony formation in SCAI-knockout cells compared with controls (Fig. 1A–C). To exclude the possibility that this phenotype resulted from off-target effects, we transfected U2OS cells with two independent BRCA2-targeting siRNAs and measured cell viability using the CellTiter-Glo luminescent ATP assay. Consistent with the colony formation assays, depletion of BRCA2 with either siRNA significantly reduced the viability of SCAI-knockout cells compared with controls (Fig. 1D).

**Figure 1.**
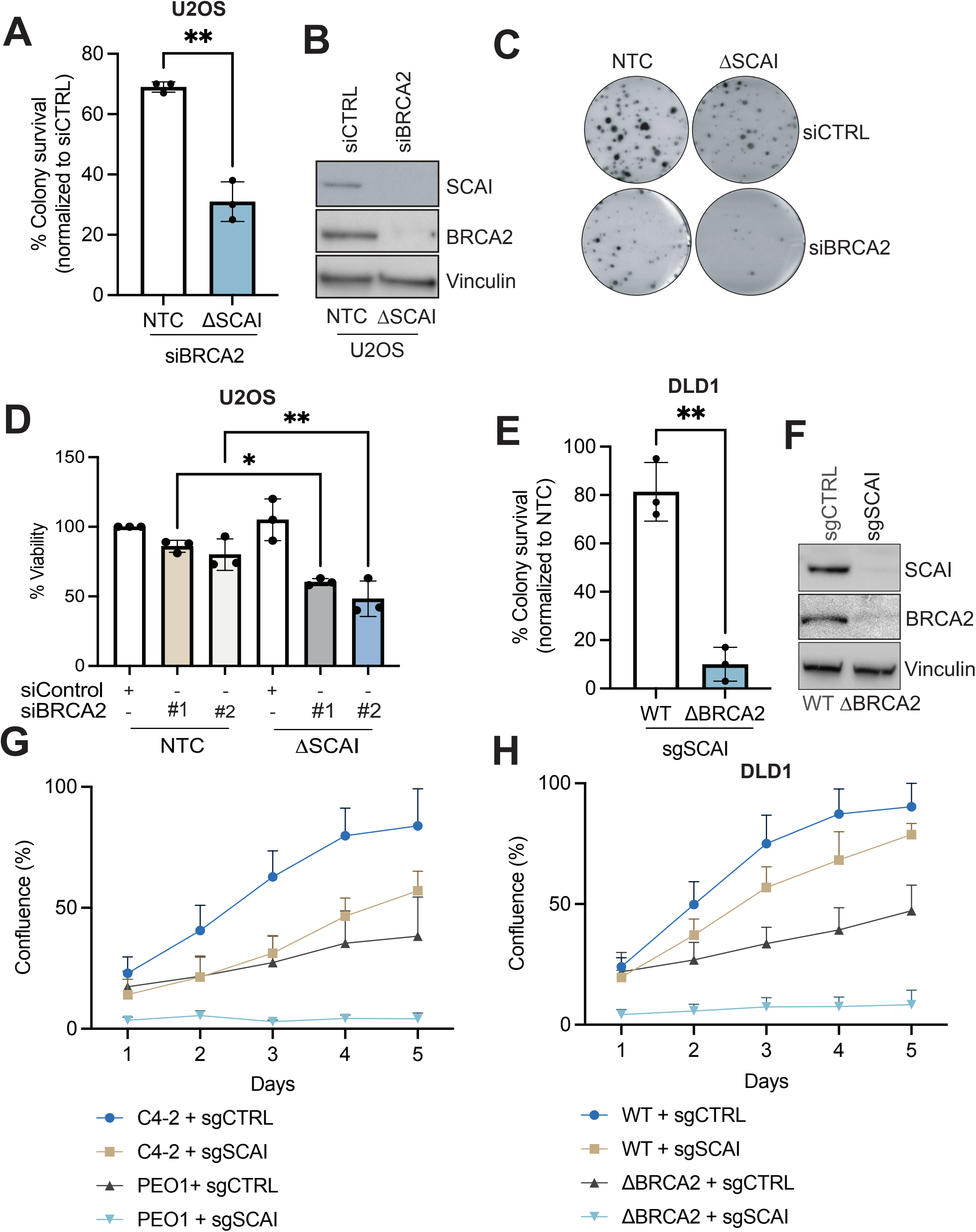
BRCA2-deficient cells depend on SCAI for survival. **A**) Quantification of colony survival after siRNA depletion of BRCA2 in control and SCAI-null U2OS cells. **B)** Representative western blot of SCAI knockout and BRCA2 knockdown in U2OS cells. **C**) Representative images of colonies for experiment shown in (A). **D**) Measurement of cell viability using the CellTiter-Glo luminescent ATP assay after siRNA-mediated knockdown of BRCA2 in control and SCAI-null U2OS cells. **E**) Clonogenic survival after CRISPR-mediated knockout of BRCA2 and SCAI in DLD1 cells. **F**) Representative western blot showing knockout of BRCA2 and SCAI in DLD1 cells. **G & H**) Cell survival was assessed using an IncuCyte microscope system after CRISPR knockout of SCAI in C4-2 & PEO1 (G), and WT and BRCA2-null DLD1 cells (H). Welch’s t-test and two-way ANOVA. For all graphs, ns p>0.05, * p<0.05, **p<0.01, *** p<0.001, **** p<0.0001.

U2OS cells maintain their telomeres via the alternative lengthening of telomeres (ALT) pathway, a recombination-dependent, telomerase-independent mechanism employed in about 5 to 10% of cancers (Bryan et al., 1995; Cesare & Reddel, 2010). To determine whether this phenotype extended to other cell types and was not unique to U2OS cells, we depleted SCAI by siRNA in wild-type and BRCA2-knockout HeLa cells, which do not have an ALT phenotype, and quantified colony formation efficiency. Similar to U2OS cells, SCAI depletion markedly reduced colony formation in BRCA2-deficient HeLa cells but had only a modest effect in wild-type cells (Fig. S1A and S1B), indicating that the survival dependency between BRCA2 and SCAI was not cell type-specific. These results also showed reciprocity in the dependency between SCAI and BRCA2, as both SCAI KO and BRCA2 KO cells relied on the other protein for survival.

REV3, the catalytic subunit of DNA polymerase ζ (Polζ), forms the Protexin complex with SCAI to protect stalled replication forks (Adeyemi et al., 2021). Polζ has also been implicated in maintaining the viability of HR-deficient cells (Taglialatela et al., 2021). We therefore asked whether depletion of REV3 would phenocopy SCAI loss. Indeed, depletion of REV3 reduced colony formation to a greater extent in BRCA2-deficient HeLa cells than in their wild-type counterparts (Fig. S1C and S1D).

To determine whether this dependency extended beyond transient siRNA-mediated depletion, we targeted SCAI using CRISPR/Cas9 in wild-type and BRCA2-knockout DLD1 colorectal adenocarcinoma cells. Targeting SCAI reduced normalized colony formation by more than eightfold in BRCA2-knockout cells compared with wild-type cells (Fig. 1E and 1F).

We next used live-cell imaging to examine the effects of SCAI loss on cell proliferation over time. In addition to DLD1 cells, we examined BRCA2-mutant PEO1 high-grade serous ovarian carcinoma cells and their BRCA2-revertant C4-2 derivatives (Guillemette et al., 2015; Sakai et al., 2009). Cells were transduced with guide RNAs targeting AAVS1 or SCAI and monitored by IncuCyte imaging (Figs. 1G–H and S1E–F).

Targeting SCAI severely compromised the growth of PEO1 and BRCA2-deficient DLD1 cells. Although SCAI loss also reduced the growth of C4-2 cells, these cells continued to proliferate throughout the experiment. Together, these results demonstrate that BRCA2 deficiency confers a dependence on SCAI across multiple cellular backgrounds.

### Loss of PALB2, but not BRCA1, confers a dependence on SCAI

PALB2 (partner and localizer of BRCA2) promotes BRCA2 stability and localization to chromatin (Xia et al., 2006). Given the close functional association between these proteins, we asked whether the dependency on SCAI extended to PALB2 loss. As observed following BRCA2 depletion, depletion of PALB2 significantly reduced colony formation in SCAI-deficient U2OS cells compared with controls (Fig. 2A and 2B).

**Figure 2.**
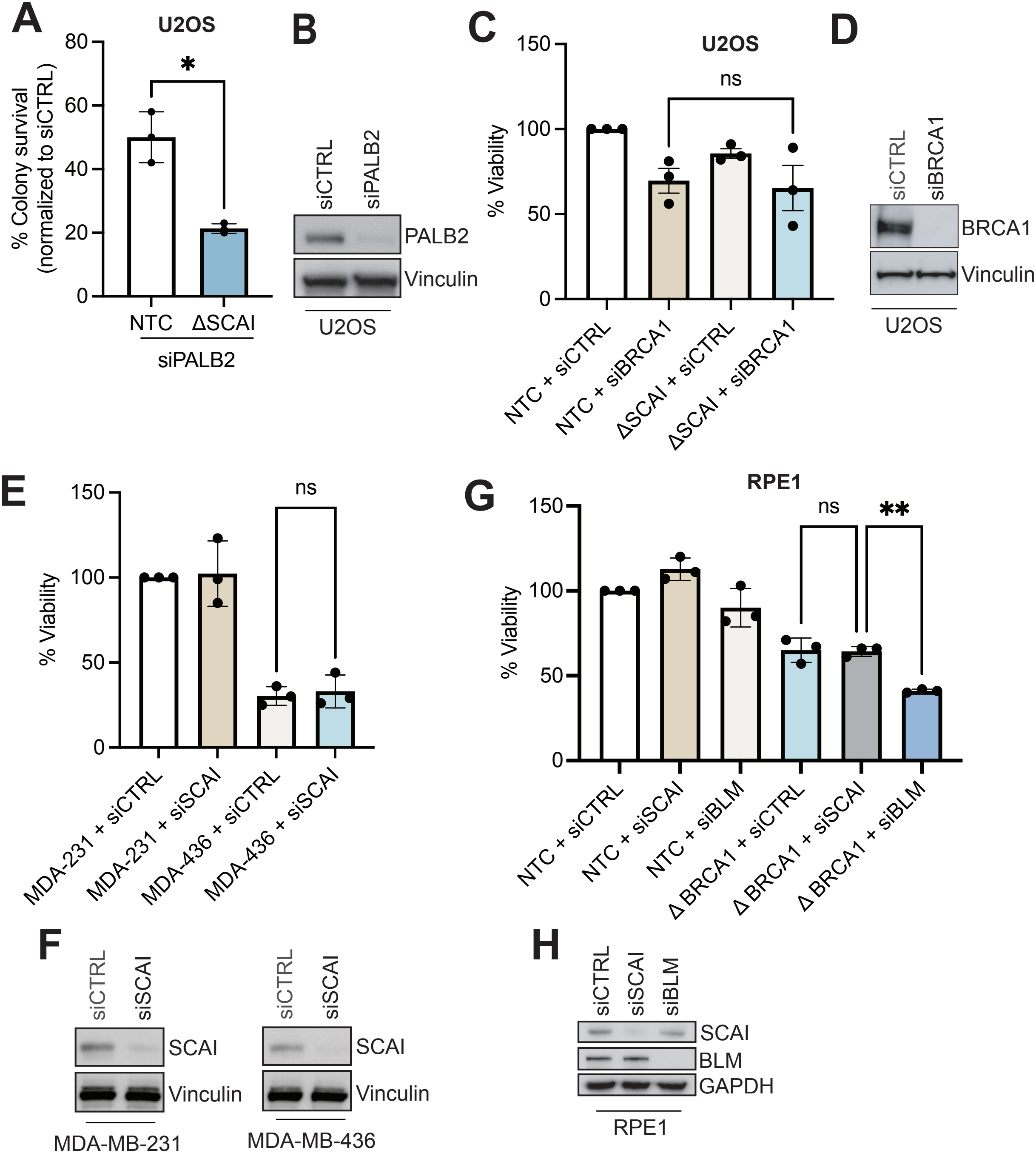
SCAI loss compromises survival following PALB2 depletion but has little effect in BRCA1-deficient cells. **A**) Colony survival after depletion of PALB2 in control and SCAI-null U2OS cells. **B**) Representative western blot of PALB2 knockdown in U2OS cells. **C**) Determination of cell viability using CellTiter-Glo luminescent after siRNA-mediated knockdown of BRCA1 in control and SCAI-null U2OS cells. Data normalized to control cells. **D**) Western blot showing knockdown of BRCA1 in U2OS cells. **E**) Cell viability after siRNA knockdown of SCAI in triple negative breast cancer cells MDA-MB-231 (BRCA1 proficient) and MBA-MB-436 (BRCA1 deficient). Full names of each cell line are abbreviated in the figure. **F**) Western blot confirming knockdown of SCAI in MDA-MB-231 and MDA-MB-436 cells. **G**) Cell viability of control and BRCA1-null RPE1 cells after treatment with BLM and SCAI siRNA. Data normalized to control cells. **H**) Verification of BLM and SCAI knockdown in RPE1 cells. Welch’s t-test and two-way ANOVA. For all graphs, ns p>0.05, * p<0.05, **p<0.01, *** p<0.001, **** p<0.0001.

PALB2 also serves as a molecular bridge between BRCA1 and BRCA2 during HR (Zhang et al., 2009). BRCA1 and BRCA2 share several synthetic lethal interactors, including PARP1, *POLQ*, APE2 and FEN1 (Ceccaldi et al., 2015; Farmer et al., 2005; Mengwasser et al., 2019). We therefore asked whether SCAI also exhibits a synthetic lethal interaction with BRCA1. To our surprise, BRCA1 depletion had comparable effects on viability in control and SCAI-knockout U2OS cells (Fig. 2C and 2D). Similarly, BRCA1 depletion did not selectively impair colony formation in SCAI-knockout HeLa cells (Fig. S2A and S2B). We next examined two non-isogenic triple-negative breast cancer cell lines. Although BRCA1-mutant MDA-MB-436 cells exhibited lower baseline viability than BRCA1-proficient MDA-MB-231 cells, SCAI depletion had little effect on viability in either cell line (Fig. 2E and 2F).

To extend these findings to an isogenic system, we depleted SCAI in control and BRCA1-knockout RPE1 cells, both of which lacked TP53. SCAI depletion did not selectively reduce colony formation in BRCA1-deficient cells (Fig. S2C). We also compared the effects of SCAI depletion with those of depleting BLM, a synthetic lethal interactor of BRCA1 (Tsukada et al., 2024; Van De Kooij et al., 2024). Whereas BLM depletion significantly reduced the viability of BRCA1-deficient RPE1 cells, SCAI depletion had little effect in the same experiment (Fig. 2G and 2H). Thus, among the HR factors examined, the dependence on SCAI was most evident following loss of BRCA2 or PALB2.

### Combined loss of BRCA2 and SCAI increases chromosome aberrations and segregation defects

BRCA2 and SCAI both play essential roles in maintaining replication fork integrity and preserving genome stability during DNA replication (Adeyemi et al., 2021; Lemay et al., 2022; Roy et al., 2012). During replication stress, loss of SCAI causes excessive replication fork resection and the accumulation of persistent single-stranded DNA gaps (Adeyemi et al., 2021; Lemay et al., 2022). Similarly, loss of BRCA2 leads to replication fork degradation and persistent ssDNA gaps (Kang et al., 2021; Panzarino et al., 2021; Vugic et al., 2023). If these replication stress-mediated DNA lesions persist when cells enter mitosis, regions of chromosomes remain under-replicated (Bhowmick et al., 2016; Minocherhomji et al., 2015). Replication stress promotes chromosome segregation defects, including chromatin bridges and micronuclei (Chan et al., 2007; Feng & Jasin, 2017; Minocherhomji et al., 2015).

To determine whether SCAI contributes to faithful chromosome segregation, we depleted SCAI in wild-type and BRCA2-knockout HeLa cells and quantified chromatin bridges following exposure to hydroxyurea (HU). HU induces replication stress by inhibiting ribonucleotide reductase and reducing intracellular deoxyribonucleotide pools (Musiałek & Rybaczek, 2021). Loss of either SCAI or BRCA2 increased the frequency of chromatin bridges. Significantly more cells exhibited bridges following combined loss of SCAI and BRCA2 than following loss of either factor alone (Fig. 3A and 3B).

**Figure 3.**
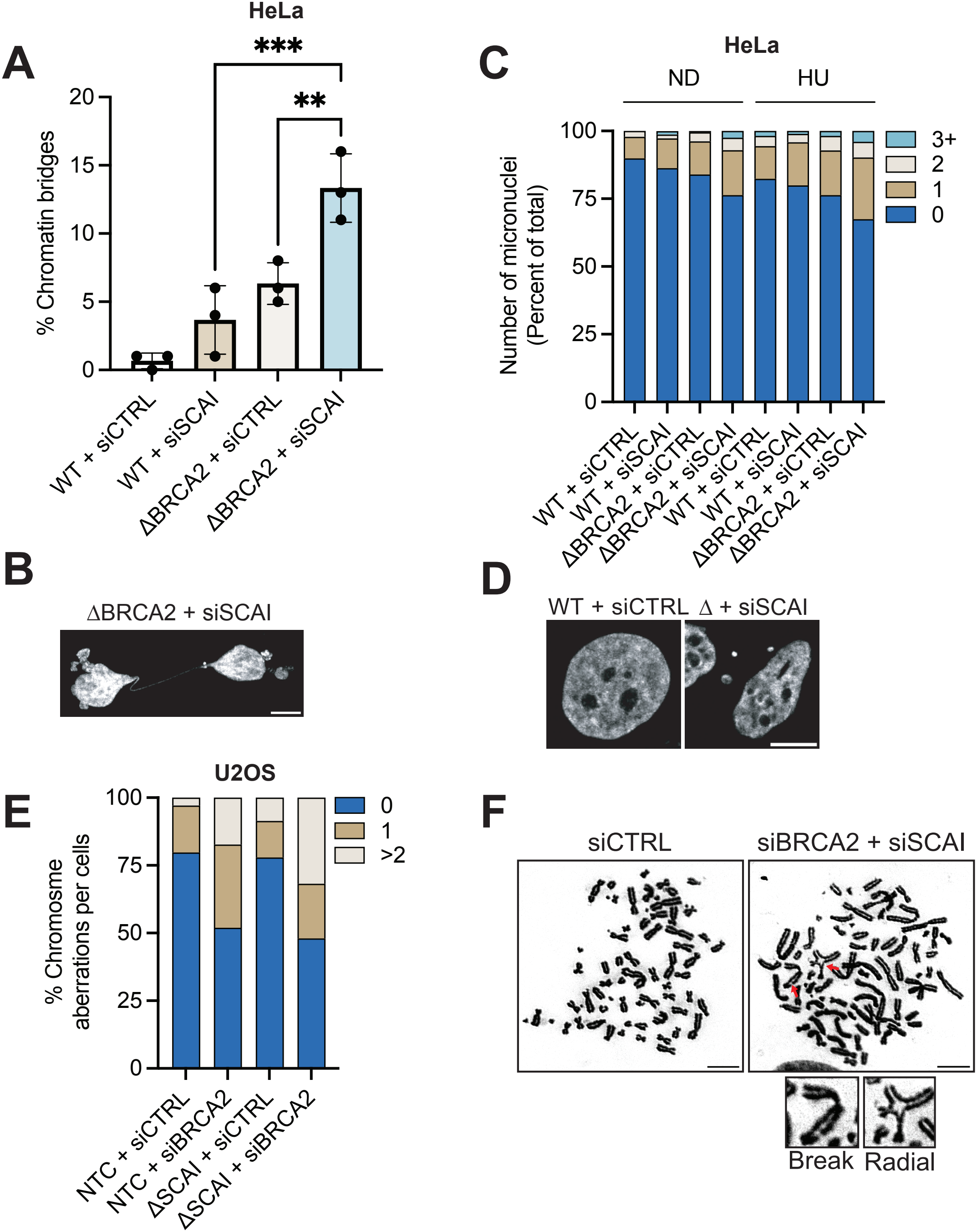
Combined loss of SCAI and BRCA2 increases chromosome aberrations and segregation defects. **A**) Quantification of chromatin bridges in SCAI-depleted WT and BRCA2-null HeLa cells. **B**) Example of chromatin bridge from experiment in (A). **C**) Percentage of micronuclei in each cell after knockdown of SCAI in the absence and presence of 2mM hydroxyurea (HU). **D**) Representative image of micronuclei from experiment in (C). **E**) Measurement of chromosomal aberrations (breaks and radials) from metaphase spreads in control and SCAI-null U2OS cells after treatment with the indicates siRNAs. **F**) Examples of chromosome breaks and radials from experiment in (E). Welch’s t-test. For all graphs, ns p>0.05, * p<0.05, **p<0.01, *** p<0.001, **** p<0.0001.

Previous studies have demonstrated that persistent chromatin bridges can generate micronuclei following bridge breakage or chromosome missegregation during mitosis (Umbreit et al., 2020; Utani et al., 2010). We therefore examined micronucleus formation in untreated and HU-treated HeLa cells. Under both conditions, SCAI depletion increased the proportion of BRCA2-deficient cells containing micronuclei. The largest fraction of cells with multiple micronuclei was observed following combined loss of SCAI and BRCA2 and exposure to HU (Fig. 3C and 3D). Parental V-C8 cells also exhibited more micronuclei than cells complemented with wild-type BRCA2 (Fig. S3A).

To directly assess structural chromosome abnormalities, we examined metaphase spreads from control and SCAI-knockout U2OS cells following BRCA2 depletion. While SCAI loss alone had a modest effect, BRCA2 depletion increased the frequency of chromosome aberrations. The proportion of metaphases containing multiple aberrations was greatest in BRCA2-depleted SCAI-knockout cells (Fig. 3E and 3F). Similar results were obtained in HeLa cells (Fig. S3B and S3C). Together, these observations indicate that loss of SCAI exacerbates chromosome instability in BRCA2-deficient cells.

### Combined loss of BRCA2 and SCAI exacerbates replication-associated DNA damage

Given the chromosome segregation defects observed upon combined loss of SCAI and BRCA2, we asked whether the two proteins make distinct contributions to replication fork protection (Adeyemi et al., 2021; Lemay et al., 2022; Schlacher et al., 2011). We sequentially labeled HeLa cells with CldU and IdU prior to HU treatment and measured the ratio of IdU to CldU tract lengths as a readout of nascent strand degradation (Fig. 4A). Depletion of either BRCA2 or SCAI reduced the IdU/CldU ratio. Co-depletion resulted in a further reduction compared with either single depletion (Fig. 4B), consistent with previous observations in U2OS cells (Lemay et al., 2022).

**Figure 4.**
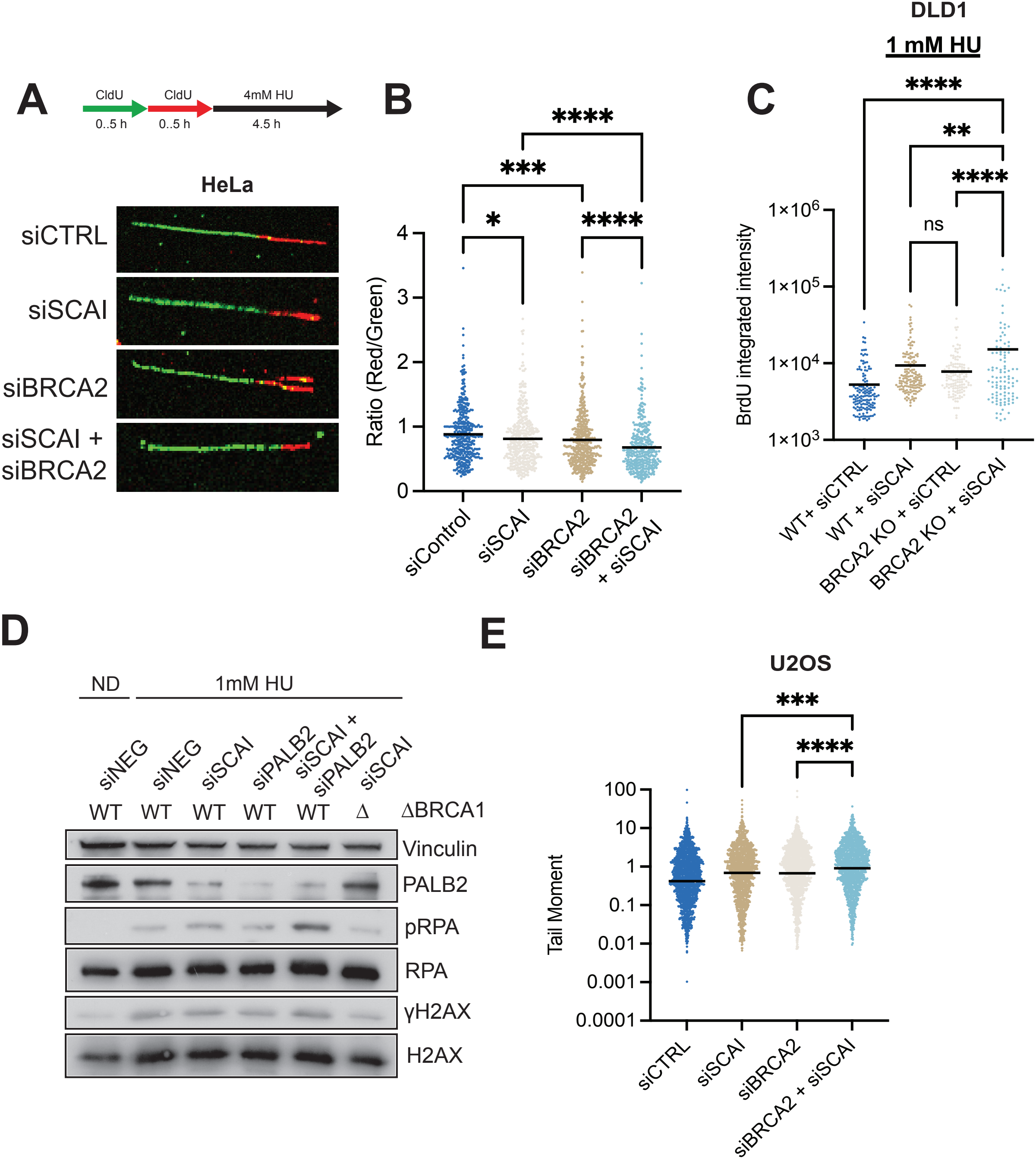
Combined loss of SCAI and BRCA2 exacerbates nascent strand degradation, ssDNA accumulation and DNA breakage. **A**) Representative images of DNA fibers from a DNA fiber assay experiment in BRCA2 and SCAI-depleted HeLa cells. Diagrams shows that DNA was sequentially pulsed with thymidine analogs CldU (green) and IdU (red) followed by incubation with 4mM of hydroxyurea for 4.5 hours. **B**) DNA fiber tract lengths measured in the experiments shown in (A). **C**) Single-stranded DNA (ssDNA) accumulation was assessed using native BrdU immunofluorescence. Cells were labeled with 10µM of BrdU for 36 hours, followed by an overnight release into BrdU-free medium to allow BrdU-labeled DNA to serve as parental strands during subsequent replication. Cells were then treated with 1mM hydroxyurea (HU) for 6 hours, fixed, and immunostained with an anti-BrdU antibody under non-denaturing conditions to detect BrdU exposed within ssDNA regions. Nuclear BrdU fluorescence integrated intensity was quantified as a measure of ssDNA accumulation. **D**) Western blot showing DNA damage in PALB2 and SCAI depleted RPE1 cells. Cells were depleted of PALB2 and SCAI followed by treatment with no drug (ND) or 1mM of hydroxyurea (HU) for 18 hours then harvested and analyzed. **E**) DNA damage was assessed by neutral comet assay in U2OS cells transfected with control, SCAI, BRCA2, or both SCAI and BRCA2 siRNAs. DNA fragmentation was evaluated by measuring the comet tail moment, which accounts for both the extent of DNA migration and the proportion of DNA within the comet tail. Each data point represents an individual comet. One-way ANOVA and Kruskal-Wallis test. For all graphs, ns p>0.05, * p<0.05, **p<0.01, *** p<0.001, **** p<0.0001.

We next used native BrdU immunofluorescence to determine whether loss of SCAI and BRCA2 led to increased exposure of ssDNA during replication stress. Following HU treatment, depletion of SCAI in BRCA2-deficient DLD1 cells resulted in a marked increase in nuclear BrdU signal compared with loss of either factor alone (Fig. 4C). We also examined the effects of combined SCAI and PALB2 depletion by immunoblotting. Following HU treatment, co-depletion of SCAI and PALB2 increased RPA phosphorylation, with a more modest increase in γH2AX (Fig. 4D).

To determine whether the replication defects were accompanied by DNA breakage, we performed neutral comet assays following HU treatment. Consistent with previous reports (Adeyemi et al., 2021; Duan et al., 2020; Moore et al., 2023), loss of SCAI or BRCA2 increased DNA breakage. Co-depletion of SCAI and BRCA2 further increased comet tail moments in U2OS cells (Fig. 4E). Similarly, SCAI depletion increased DNA breakage in BRCA2-deficient DLD1 cells (Fig. S4A).

### BRCA2 loss increases total and chromatin-associated SCAI protein levels

BRCA2 promotes the recruitment and stabilization of RAD51 at sites of DNA damage, where RAD51 mediates homologous recombination (Jensen et al., 2010; Liu et al., 2010). BRCA2 also stabilizes RAD51 filaments at stalled replication forks, where RAD51 protects nascent DNA from nucleolytic degradation and preserves replication fork integrity (Schlacher et al., 2011). Although SCAI has been implicated in the replication stress response (Adeyemi et al., 2021; Lemay et al., 2022), whether it contributes to RAD51 recruitment or loading remains unclear. To determine whether the synthetic lethal interaction between BRCA2 and SCAI results from impaired RAD51 loading, we examined chromatin-associated RAD51 by chromatin fractionation in HeLa cells under normal conditions and following HU-induced replication stress. In agreement with previous studies (Petermann et al., 2010), HU treatment increased chromatin-associated RAD51 in wild-type cells regardless of SCAI protein status (Fig. 5A). In contrast, BRCA2-deficient cells displayed reduced RAD51 association with chromatin during replication stress. Similar results were seen in DLD1 cells (Fig. S5A). These observations suggest that the dependency on SCAI is unlikely to result from a further reduction in bulk chromatin-associated RAD51.

**Figure 5.**
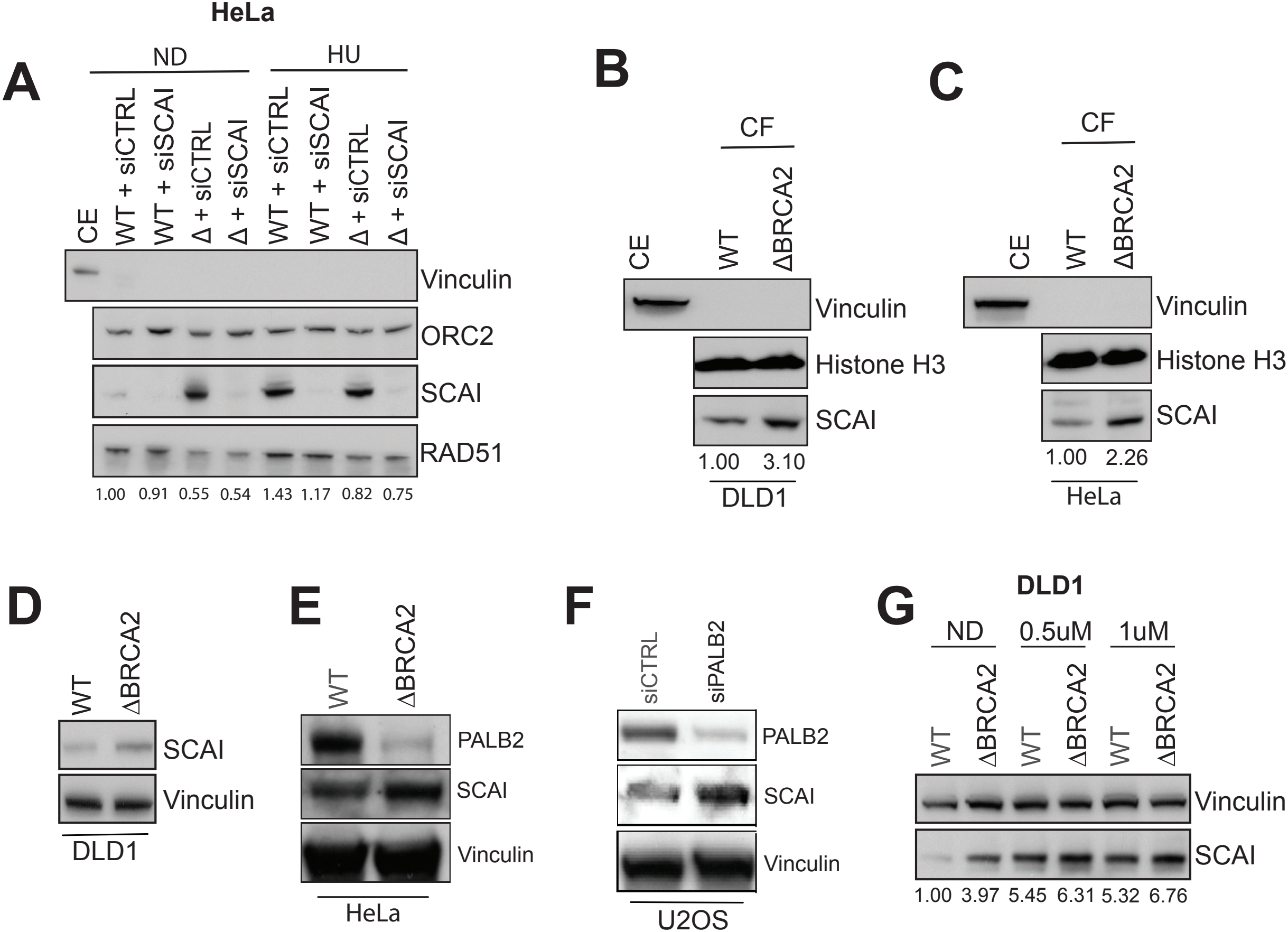
Loss of BRCA2 or PALB2 increases SCAI protein abundance. **A**): Representative western blot showing recruitment of RAD51 and SCAI to chromatin in no drug (ND) and hydroxyurea (HU) treatment conditions from a chromatin fractionation (CF) experiment in WT and BRCA2 KO HeLa cells. Cells were incubated with 2mM of HU for 18 hours, harvested, and analyzed. RAD51 protein levels were quantified and normalized to WT cells treated with control siRNA with ND treatment. **B&C**) Recruitment of SCAI to chromatin in WT and BRCA2 KO DLD1 (B) and HeLa (C) cells from a chromatin fractionation experiment. SCAI protein levels were normalized to WT cells. **D**) Total SCAI protein levels in WT and BRCA2 KO DLD1 cells. **E&F**) Total SCAI protein levels in the absence of PALB2 (E) and BRCA2 (F). **G**) SCAI protein levels in WT and BRCA2-null DLD1 cells after treatment with no drug (ND) or the indicated doses of cisplatin for 18 hours. SCAI protein levels were normalized to ND treated WT cells.

While examining chromatin-associated RAD51, we noted that BRCA2-deficient HeLa cells accumulated more SCAI on chromatin than wild-type cells (Fig. 5A). We confirmed this observation in independent chromatin preparations from DLD1 and HeLa cells (Fig. 5B and 5C). To determine whether this increase was confined to the chromatin fraction, we examined SCAI levels in whole-cell lysates. Loss of BRCA2 increased total SCAI protein levels in both DLD1 and HeLa cells (Fig. 5D and 5E). We also observed increased SCAI protein levels following transient depletion of PALB2 in U2OS cells and following HU treatment in DLD1 cells (Fig. 5F and 5G).

Increased transcription of a synthetic lethal partner can buffer the effects of tumor suppressor loss (Haider et al., 2025). We therefore asked whether BRCA2 loss increased SCAI transcript abundance. Unexpectedly, SCAI transcript levels were significantly lower in BRCA2-knockout DLD1 and HeLa cells than in their wild-type counterparts (Fig. S5B and S5C). SCAI knockout did not significantly alter BRCA2 transcript levels in U2OS cells, nor did acute BRCA2 depletion significantly change SCAI transcript levels in DLD1 cells (Fig. S5D and S5E). Thus, increased SCAI protein abundance in BRCA2-knockout cells cannot be explained by an increase in SCAI mRNA.

### PRIMPOL depletion suppresses elevated RPA phosphorylation following combined SCAI and BRCA2 loss

We next asked whether loss of SCAI exacerbates replication stress in BRCA2-deficient cells in the absence of exogenous replication stress. BRCA2-deficient DLD1 cells exhibited elevated levels of phosphorylated RPA (pRPA) compared with wild-type cells. SCAI depletion further increased pRPA levels (Fig. 6A). We observed similar results in HeLa cells (Fig. S6A) and confirmed the increase in nuclear pRPA by immunofluorescence in DLD1 cells (Fig. 6B and 6C). To determine whether the increase in RPA phosphorylation was accompanied by ssDNA accumulation, we repeated the native BrdU assay in the absence of HU. SCAI depletion increased the amount of exposed ssDNA in BRCA2-deficient DLD1 cells (Fig. 6D).

**Figure 6.**
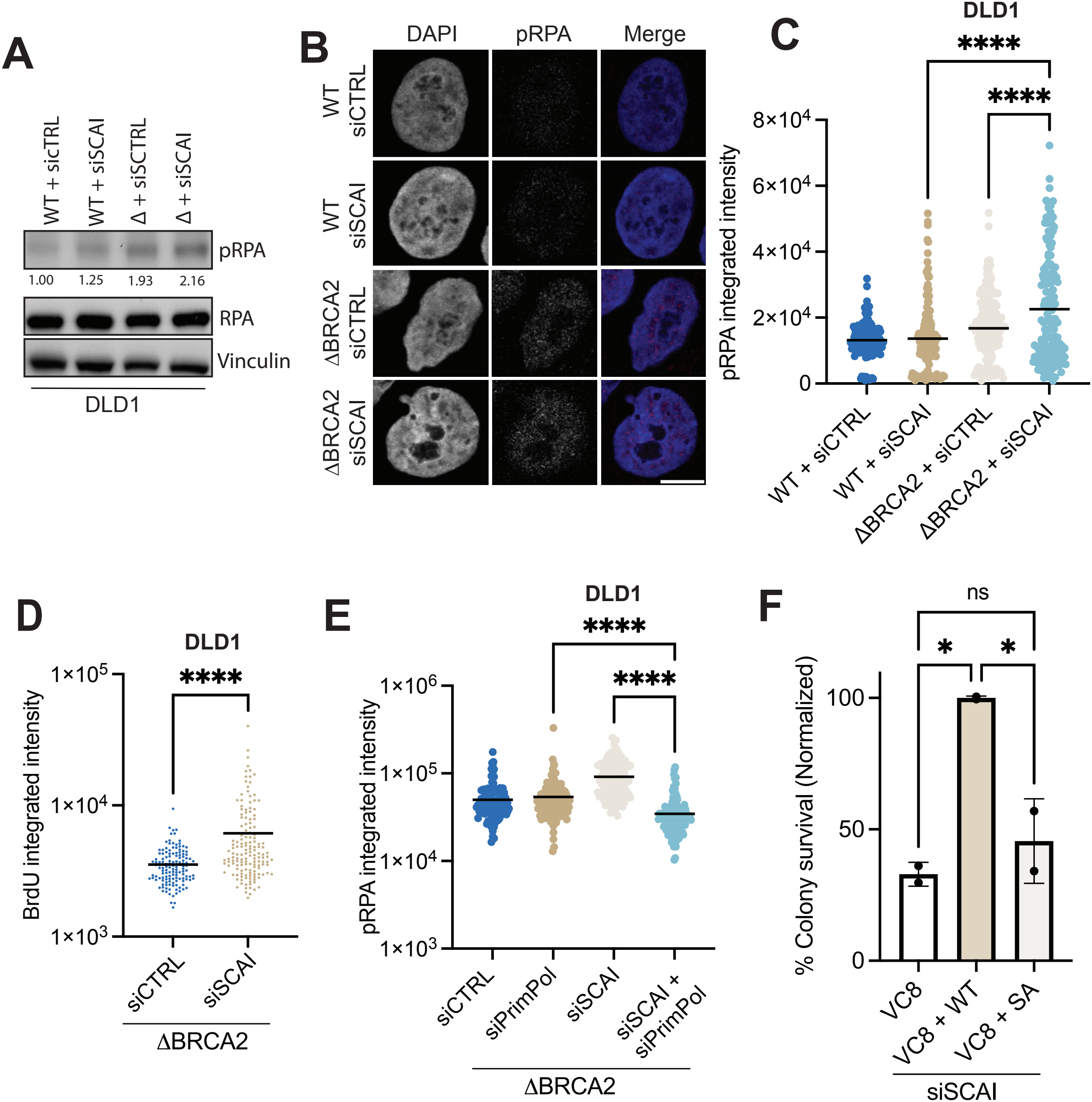
PRIMPOL depletion suppresses elevated RPA phosphorylation in SCAI-depleted BRCA2-deficient cells. **A**) Illustrative image of pRPA protein levels in SCAI-depleted DLD1 cells. Cells were arrested in S-phase using thymidine. pRPA protein levels were normalized to WT cells treated with control siRNA. **B**) Representative immunofluorescence image of endogenous pRPA levels in WT and BRCA2 KO DLD1 cells. Cells were treated with the indicated siRNAs and then double-blocked in S-phase using 2mM of thymidine. **C**) Analysis of pRPA fluorescence intensity from experiment in (B). **D**) Analysis of nuclear BrdU fluorescence integrated intensity as a measure of ssDNA accumulation. **E**) Fluorescence intensity of pRPA in BRCA2 KO DLD1 cells after treatment with the indicated siRNAs. **F**) Measurement of colony survival from rescue experiments done in SCAI-depleted VC8 cells. Parental VC8 cells were complemented with WT= WT BRCA2 and SA= BRCA2 S3291A mutant. Kruskal-Wallis and two-way ANOVA test. For all graphs, ns p>0.05, * p<0.05, **p<0.01, *** p<0.001, **** p<0.0001.

One way that replication-associated DNA damage is processed is via PRIMPOL-mediated repriming, which enables DNA synthesis to resume downstream of replication-blocking lesions, leaving behind single-stranded DNA (ssDNA) gaps that must subsequently be filled to preserve genome integrity (Mourón et al., 2013; Quinet et al., 2020). BRCA2 plays important roles in both limiting PRIMPOL-mediated gap formation and facilitating the subsequent protection and repair of these gaps (Kang et al., 2021; Tirman et al., 2021). We therefore asked whether PRIMPOL contributes to the increase in RPA phosphorylation following combined loss of SCAI and BRCA2. Co-depletion of PRIMPOL markedly suppressed the increase in pRPA observed upon SCAI depletion in BRCA2-deficient DLD1 cells (Fig. 6E).

Finally, to determine which functions of BRCA2 are critical for survival in the absence of SCAI, we performed colony formation assays in BRCA2-deficient Chinese hamster V-C8 cells and derivatives complemented with wild-type BRCA2 or BRCA2 S3291A. This mutant retains HR activity but is defective in fork protection and has also been reported to impair gap suppression in V-C8 cells (Lim et al., 2024; Schlacher et al., 2011). Wild-type BRCA2 restored colony formation following SCAI depletion (Figs. 6F and S6B). In contrast, survival of cells expressing BRCA2 S3291A was significantly lower than that of cells expressing wild-type BRCA2 and did not differ significantly from that of parental V-C8 cells (Fig. 6F). These findings suggest that HR proficiency alone is insufficient to restore survival following SCAI depletion.

### SCAI limits MMEJ utilization in BRCA2-deficient cells and functions alongside RAD52 to preserve genome integrity

Despite the pronounced accumulation of ssDNA upon combined loss of SCAI and BRCA2, depletion of SCAI did not significantly increase γH2AX levels in BRCA2-deficient DLD1 cells in the absence of drug treatment (Fig. 7A). Similarly, SCAI depletion did not significantly alter the maximum enrichment of γH2AX within 53BP1 nuclear bodies in BRCA2-deficient cells (Fig. S7A and S7B). In the absence of functional HR, cells increasingly rely on alternative repair mechanisms, including POLθ-mediated end joining, to maintain viability (Ceccaldi et al., 2015; Mateos-Gomez et al., 2015). Moreover, SCAI has previously been shown to restrict POLθ-mediated repair of DNA intermediates generated during interstrand crosslink repair (Schubert et al., 2022). We therefore asked whether combined loss of SCAI and BRCA2 alters the utilization of this pathway. Consistent with a role for POLθ in limiting DNA damage in BRCA2-deficient cells, inhibition of POLθ resulted in a marked increase in γH2AX levels in BRCA2-mutant DLD1 cells (Fig. 7B).

**Figure 7.**
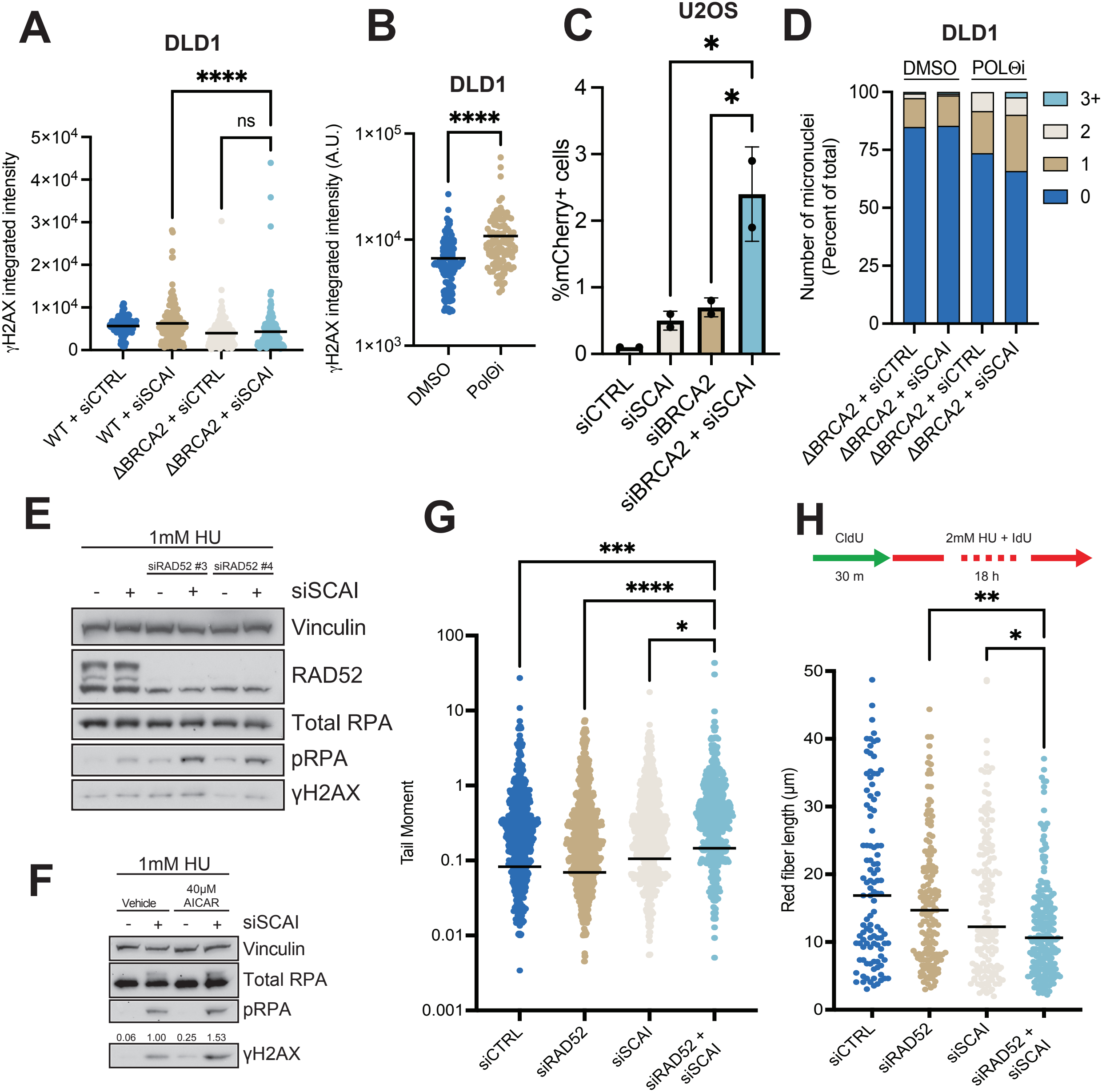
SCAI limits MMEJ in BRCA2-depleted cells and acts alongside RAD52 during replication stress. **A)** Fluorescence intensity of γH2AX in WT and BRCA2-null DLD1 cells. Cells were treated with the indicated siRNAs and then double-blocked in S-phase using 2mM of thymidine. **B**) γH2AX fluorescence intensity in SCAI-depleted BRCA2-null DLD1 cells treated with DMSO or 5uM of POLΘ inhibitor RP-6685 for 72 hours. **C**) Quantification of MMEJ activity using a reporter in BRCA2 and SCAI-depleted U2OS cells. The percentage of mCherry-positive (+) cells, indicating MMEJ activity, among BFP-positive cells was determined by flow cytometry 72 h after transfection with I-SceI–T2A–BFP. **D**) Quantification of the number of micronuclei in BRCA2 KO DLD1 cells treated with the indicated siRNAs. 48 hours after knockdown, cells were incubated with DMSO or 5uM of RP-6685 for 72 hours, fixed, and analyzed. **E**) Representative western blot of DNA damage after loss of RAD52 and SCAI using two independent RAD52 siRNAs in RPE1 cells. Cells were treated with 1mM of hydroxyurea (HU) for 18 hours. **F**) Representative western blot showing DNA damage in control and SCAI-depleted RPE1 cells in the absence and presence of the drug AICAR. **G**) Assessment of DNA damage from a neutral comet assay experiment. **H**) DNA fiber analysis following individual or combined depletion of RAD52 and SCAI under prolonged replication stress. Diagram shows cells were pulse-labeled with CldU for 30 min, followed by incubation with IdU in the presence of 2mM of hydroxyurea (HU) for 18 hours. DNA fiber tract lengths were measured to assess replication-associated DNA synthesis under replication stress. Each data point represents an individual DNA fiber. Two-way ANOVA and Kruskal-Wallis test followed by Dunn’s multiple comparison test. For all graphs, ns p>0.05, * p<0.05, **p<0.01, *** p<0.001, **** p<0.0001.

To assess MMEJ directly, we used U2OS cells carrying a reporter in which repair of an I-SceI-induced DSB using flanking microhomologies restores mCherry expression (Fleury et al., 2023; Ortega et al., 2026). We found that concomitant depletion of SCAI and BRCA2 significantly increased MMEJ activity relative to depletion of either factor alone (Fig. 7C). Furthermore, POLθ inhibition increased micronucleus formation in BRCA2-deficient DLD1 cells, with the highest proportion of micronucleated cells observed following SCAI depletion (Fig. 7D). These observations suggest that combined loss of SCAI and BRCA2 increases the utilization of MMEJ and that POLθ-mediated repair limits the accumulation of DNA damage arising in this context.

Like SCAI, the ssDNA-binding protein RAD52 is required for the survival of BRCA2-deficient cells (Feng et al., 2011). RAD52 has also been implicated in the protection and recovery of stalled replication forks and in restricting premature engagement of POLθ-mediated repair of replication-associated DNA breaks (Llorens-Agost et al., 2021; Malacaria et al., 2019). Given these functional similarities, we asked whether SCAI and RAD52 operate within the same pathway to safeguard genome integrity. Co-depletion of SCAI and RAD52 in U2OS cells exacerbated the accumulation of phosphorylated RPA following exposure to HU (Fig. 7E). Similar results were obtained upon pharmacological inhibition of RAD52 using AICAR (Sullivan et al., 2016) in SCAI-depleted cells (Fig. 7F). Consistent with these observations, neutral comet assays revealed significantly elevated DNA damage upon simultaneous depletion of SCAI and RAD52 relative to depletion of either factor alone (Fig. 7G).

Finally, using DNA fiber assays to monitor DNA synthesis during prolonged replication stress, we found that concomitant depletion of SCAI and RAD52 further reduced nascent DNA tract lengths relative to either individual depletion (Fig. 7H). Collectively, these findings support a model in which SCAI and RAD52 make non-redundant contributions to preserving genome integrity during replication stress.

## DISCUSSION

We previously found that BRCA2-mutant cells were sensitive to loss of SCAI (Adeyemi et al., 2021). Here we show that this dependency extends across several cellular backgrounds and is shared by cells depleted of PALB2. Surprisingly, although BRCA1 and BRCA2 cooperate in HR and share a number of synthetic lethal interactors, loss of BRCA1 did not confer a similar dependence on SCAI in the models examined. These observations raised the question of which functions of BRCA2 become particularly important in the absence of SCAI.

### Replication-associated functions of BRCA2 contribute to the dependence on SCAI

A few observations suggest that a defect in HR alone is insufficient to explain this dependency. The observation of a unique synthetic lethality that was not shared between BRCA1 and BRCA2, both of which are important for HR, our finding that depletion of SCAI did not appreciably reduce the association of RAD51 with chromatin following replication stress. Additionally, whereas wild-type BRCA2 restored colony formation following SCAI depletion in V-C8 cells, the HR-proficient BRCA2 S3291A mutant failed to restore survival to the same extent. The C-terminal interaction of BRCA2 with RAD51 disrupted by this mutation is important for the protection of stalled replication forks (Longo et al., 2025; Schlacher et al., 2011). A requirement for this interaction in suppressing ssDNA gaps has also been reported in V-C8 cells, although the gap phenotype varies among studies (Lim et al., 2024; Panzarino et al., 2021; Vugic et al., 2023). Thus, the complementation experiments implicate replication-associated functions of BRCA2 in the dependence on SCAI and we envisage that SCAI likely contributes to both fork protection and gap suppression.

An unexpected finding was that BRCA2-deficient cells accumulated more SCAI protein both in whole-cell lysates and on chromatin despite a reduction in SCAI transcript levels. We also observed increased SCAI protein levels following PALB2 depletion. These findings suggest that the response to BRCA2 loss involves post-transcriptional regulation of SCAI. An increase in the cellular abundance of SCAI could itself account for the increase on chromatin. Whether BRCA2 loss alters SCAI synthesis or turnover, or additionally favors its retention at sites of replication stress, remains to be determined.

### SCAI limits the accumulation of replication-associated DNA damage

BRCA2 stabilizes RAD51 filaments at reversed forks, whereas the SCAI–REV3 complex limits EXO1-dependent processing of stalled forks (Adeyemi et al., 2021; Mijic et al., 2017; Schlacher et al., 2011). Consistent with these complementary activities, nascent strand degradation was most pronounced following combined depletion of SCAI and BRCA2. In BRCA2-deficient cells, loss of SCAI also increased the amount of exposed ssDNA even in the absence of exogenous replication stress. This observation raises the possibility that lesions arising during unperturbed S phase contribute to the loss of viability.

PRIMPOL-mediated repriming allows replication to proceed beyond a lesion at the expense of leaving a gap in the nascent strand (Mourón et al., 2013; Quinet et al., 2020). BRCA2 limits repriming and promotes subsequent gap repair, while SCAI restricts the nucleolytic processing of ssDNA gaps (Kang et al., 2021; Lemay et al., 2022; Tirman et al., 2021). In this regard, it was striking that PRIMPOL depletion suppressed the increase in RPA phosphorylation accompanying SCAI depletion in BRCA2-deficient cells. One possibility is that increased repriming in the absence of BRCA2 generates intermediates that are particularly susceptible to nucleolytic processing upon loss of SCAI. The sensitivity of BRCA2-deficient cells to REV3 depletion is also consistent with a role for Polζ in filling gaps left by repriming (Taglialatela et al., 2021).

### Repair pathway choice and chromosome stability

Following replication stress, cells lacking both SCAI and BRCA2 accumulated DNA breaks and exhibited increased chromosome aberrations, chromatin bridges and micronuclei. Surprisingly, under unperturbed conditions, SCAI depletion did not further increase bulk nuclear γH2AX in BRCA2-deficient cells. We therefore considered whether alternative repair pathways might limit the persistence of DNA breaks. Indeed, combined depletion of SCAI and BRCA2 markedly increased MMEJ reporter activity. Although MMEJ can introduce deletions and other sequence alterations (Carvajal-Garcia et al., 2020; Mateos-Gomez et al., 2015), inhibition of POLθ increased γH2AX in BRCA2-mutant cells, and micronuclei were most frequent in POLθ-inhibited cells lacking both factors. Thus, increased MMEJ may help resolve lesions that would otherwise compromise chromosome segregation. The extent to which mutagenic repair contributes to the chromosome abnormalities observed here remains unclear.

The observation that SCAI limits MMEJ in BRCA2-depleted cells prompted us to examine its relationship with RAD52, which also restricts POLθ-mediated repair and is required for survival in BRCA2-deficient cells (Feng et al., 2011; Llorens-Agost et al., 2021). In U2OS cells, depletion of RAD52 exacerbated the DNA breakage observed upon SCAI loss. Co-depletion also compromised DNA synthesis during prolonged replication stress. These findings suggest that SCAI and RAD52 make non-redundant contributions to the maintenance of genome integrity. Whether they act on distinct replication intermediates or at different stages in their processing is an important question for future studies.

Together, our findings support a model in which SCAI limits the accumulation and processing of vulnerable replication intermediates in BRCA2-deficient cells, thereby preserving chromosome integrity and cell viability (Fig. 8). The difference in sensitivity to SCAI loss between BRCA2-mutant PEO1 cells and their BRCA2-revertant C4-2 counterparts further suggests that the functional status of BRCA2 may influence this dependency. It will be important to establish whether tumors that retain BRCA2 deficiency following acquisition of PARP inhibitor resistance remain dependent on SCAI for survival.

**Figure 8.**
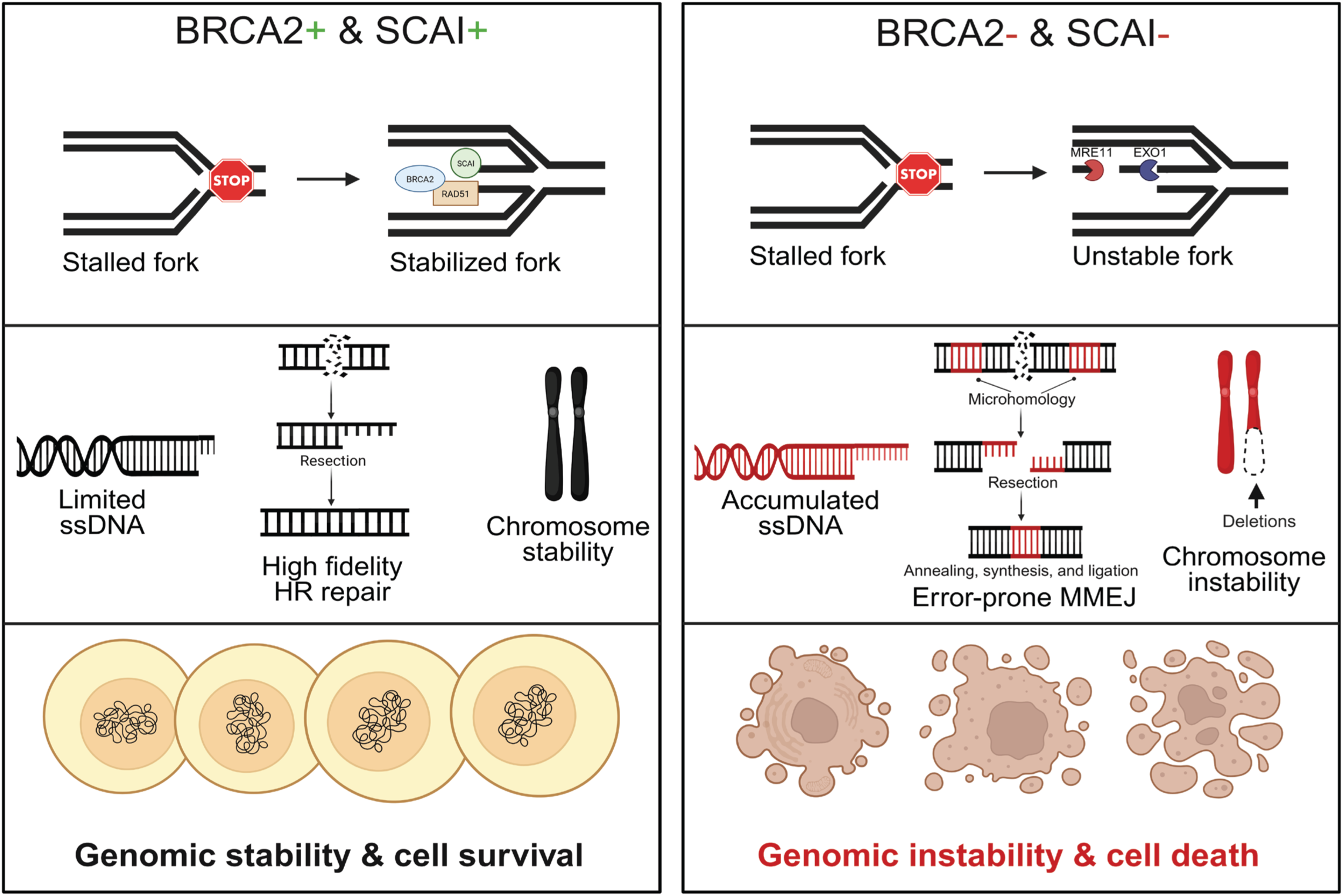
Proposed model for the synthetic lethal interaction between SCAI and BRCA2. In BRCA2- and SCAI-proficient cells, stalled replication forks are protected from excessive nuclease-mediated degradation, limiting ssDNA accumulation and maintaining genomic stability. Functional homologous recombination (HR) enables high-fidelity repair of DNA double-strand breaks, promoting cell survival. Combined loss of BRCA2 and SCAI compromises replication fork protection, leading to excessive nascent strand degradation, ssDNA accumulation, and replication-associated DNA damage. In the absence of functional HR, cells increasingly engage error-prone microhomology-mediated end joining (MMEJ), which is proposed to contribute to chromosomal aberrations, genomic instability, and ultimately synthetic lethality.

## METHODS

### Cell lines and culture methods

U2OS cells were cultured in McCoy’s 5A medium supplemented with 10% fetal bovine serum (FBS) and 1% penicillin–streptomycin. RPE1 cells were maintained in DMEM/F12 medium containing 10% FBS and 1% penicillin–streptomycin. BRCA2-deficient and control HeLa (gifted by George-Lucian Moldovan), MDA-MB-231, MDA-MB-431, C4-2, PEO1, V-C8, and HEK293T cells were grown in Dulbecco’s Modified Eagle Medium (DMEM) supplemented with 10% FBS and 1% penicillin–streptomycin, while DLD1 cells (gifted by Judit Jimenez-Sainz and Priyanka Verma) were cultured in RPMI-1640 medium containing 10% FBS and 1% penicillin–streptomycin. All cell lines were maintained at 37°C in a humidified incubator with 5% CO₂ and were routinely passaged using 0.25% trypsin–EDTA for cell dissociation.

### siRNA transfections

U2OS, RPE1, HeLa, DLD1, and V-C8 cells were transfected with siRNA at a final concentration of 20–40 nM using Lipofectamine RNAiMAX (Invitrogen, Cat. No. 13778075) according to the manufacturer’s protocol. Reverse transfection was performed during cell seeding, and in some experiments a second siRNA transfection was carried out 24 hours later to improve knockdown efficiency. Cells were harvested 2–4 days after the initial transfection and processed or treated with the indicated dose of HU followed by downstream analysis as described for each experiment. Unless otherwise specified, siRNAs were obtained as ON-TARGETplus SMARTpool reagents (Dharmacon). AllStars Negative Control siRNA (Qiagen) was used as the non-targeting control.

### Virus production and viral transduction

Lentiviral particles were produced in HEK293T cells by transient transfection using PolyJet (SignaGen) according to the manufacturer’s recommendations. Culture supernatants containing lentivirus were collected 48 and 72 hours after transfection and passed through 0.22-μm low protein-binding filters. All lentiviral transductions were performed in the presence of polybrene. Following infection, DLD1, C4-2, and PEO1 cells were selected with puromycin (1 μg/mL) for 3 days, and experiments were performed as described.

### Generation of CRISPR-knockout cells

SCAI gRNA sequences were annealed and cloned into LentiCrispr v2 (Addgene). After virus generation, DLD1, C4-2, and PEO1 cells were infected and selected using 1 μg/mL of puromycin for 3 days. Cells were pooled, and SCAI knockout status was ascertained by western blotting.

### Clonogenic survival assay

Where indicated, cells were reverse transfected with the appropriate siRNAs or transduced with gRNAs as described above. Following siRNA treatment or viral transduction and selection, cells were then seeded into six-well plates at the same densities. After 7–10 days of growth, colonies were fixed, stained with crystal violet, and quantified using a colony-counting pen (VWR).

### Immunoblots

Cells were harvested and lysed either in ice-cold RIPA buffer for 15–30 minutes or, when whole-cell lysates were required, in SDS lysis buffer (50 mM Tris-HCl, pH 6.8, 100 mM NaCl, 1% SDS, 10 mM NaF, and 7% glycerol). Samples prepared in SDS lysis buffer were sonicated to reduce viscosity before analysis. Lysates were clarified by centrifugation when appropriate, and protein concentrations were determined using the Bradford assay on an Eppendorf BioPhotometer. Equal amounts of protein were mixed with sample loading buffer, resolved by SDS-polyacrylamide gel electrophoresis (SDS-PAGE), and transferred to membranes. Membranes were blocked in 5% (w/v) nonfat milk prepared in Tris-buffered saline containing Tween-20 (TBST) prior to incubation with the indicated primary antibodies. Immunoblot signals were quantified using ImageJ software.

BRCA2 western blots were performed as previously described (Moro et al., 2015). Briefly, cells were washed once with ice-cold phosphate-buffered saline (PBS), collected by centrifugation, and lysed on ice for 15 minutes in RIPA lysis buffer. Lysates were then centrifuged at 12,000 × *g* for 12 minutes at 4°C, and the supernatant was collected. Equal amounts of protein were mixed with LDS sample buffer and 0.5 M dithiothreitol (DTT) and denatured at 55°C for 10 minutes. Proteins were separated on 3–8% Tris-acetate SDS-polyacrylamide gels at 120 V for approximately 2 hours, transferred to 0.45-μm polyvinylidene difluoride (PVDF) membranes, blocked in 5% nonfat dry milk for 1 hour at room temperature, and incubated overnight at 4°C with BRCA2 primary antibody.

### Quantitative Reverse Transcription PCR (RT-qPCR)

Total RNA was extracted using TRIzol Reagent (Invitrogen) according to the manufacturer’s protocol. RNA concentration and purity were measured using a NanoDrop spectrophotometer, and 1 μg of RNA was reverse transcribed using the High-Capacity cDNA Reverse Transcription Kit (Applied Biosystems). Gene expression was quantified by RT-qPCR using PowerUp SYBR Green Master Mix (Applied Biosystems) on a QuantStudio 5 Real-Time PCR System (Applied Biosystems). Relative transcript levels were normalized to GAPDH and calculated using the 2^−ΔΔCt^ method.

### Cell viability assays

Cell viability was measured using the CellTiter-Glo 2.0 Luminescent Cell Viability Assay (Promega) following the manufacturer’s protocol. Cells were reverse transfected with the indicated siRNAs, seeded into 96-well plates (500–1,000 cells per well; n = 3), and cultured for 48 hours before luminescence was measured using a BioTek FLx800 plate reader.

### Live-Cell Proliferation Assay

Cell proliferation was monitored using the IncuCyte® SX5 Live-Cell Analysis System (Sartorius). Cells were transduced with the indicated gRNAs and selected with puromycin for 72 hours. Following selection, cells were seeded at equal densities in triplicate into 96-well plates (Greiner Bio-One, Cat. No. 655098). Twenty-four hours after plating, Cytotox Green Reagent (Sartorius, Cat. No. 4633) was added to the culture medium at a final concentration of 250 nM to label dead cells throughout the experiment. Plates were then placed in the IncuCyte SX5 live-cell imager and maintained under standard culture conditions for continuous imaging over 6 days. Phase-contrast and fluorescence images were acquired every 24 hours to monitor cell proliferation and cell death, respectively. Cell proliferation was quantified as percent confluence using the IncuCyte Classic Confluence Analysis software (Sartorius), while Cytotox Green fluorescence was used to assess cell death over the course of the experiment.

### Immunofluorescence assays

Cells were transfected with the indicated siRNAs and seeded onto glass coverslips in six-well plates for 48–72 hours. Cells were then washed with phosphate-buffered saline (PBS), fixed in 4% paraformaldehyde for 15 minutes, and permeabilized with 0.5% Triton X-100 in PBS for 10 minutes. For experiments requiring chromatin-associated protein detection, cells were pre-extracted for 5 minutes on ice using cytoskeleton buffer (10 mM PIPES, pH 6.8, 100 mM NaCl, 300 mM sucrose, 1 mM MgCl₂, 1 mM EGTA, 0.5% Triton X-100) prior to fixation. Cells were then blocked with 3% bovine serum albumin (BSA) in PBS and sequentially incubated with the appropriate primary and fluorophore-conjugated secondary antibodies. Coverslips were mounted using Fluoromount-G containing DAPI (SouthernBiotech) to visualize nuclei, and images were acquired using a Leica Stellaris8 confocal microscope.

### Chromatin bridge and micronuclei analysis

Cells were transfected with the indicated siRNAs. The following day, siRNA transfection was performed again to enhance gene knockdown and cells were seeded onto glass coverslips in six-well plates. 48 hours after initial transfection, cells were treated with the indicated dose of HU for 18 hours. After 18 hours, HU was washed out, and cells were allowed to recover for 18 hours. Cells were then fixed and imaged as described above. Images were analyzed in FIJI, and chromatin bridges and micronuclei were quantified using DAPI signal.

### Metaphase spreads

HeLa and U2OS cells were reverse transfected with the indicated siRNAs. To enhance gene knockdown, a second transfection was performed 24 hours later using the same siRNAs and transfection reagent. Forty-eight hours after the initial transfection, cells were treated with the indicated dose of HU for 18 hours and then allowed to recover. Cells were then incubated with colcemid (100 ng/mL) for 2 hours to arrest cells in metaphase before being subjected to hypotonic swelling in a 1:2 solution of 0.075 M KCl and 0.9% sodium citrate for 10 minutes. Chromosome spreads were prepared by fixation in a 3:1 methanol: acetic acid solution and stained with Giemsa. Fifty metaphase spreads were scored for chromosomal abnormalities in each experimental condition. Images were acquired using a Zeiss Axiovert 200 M microscope equipped with AxioVision imaging software.

### Chromatin fractionation

Chromatin fractionation was performed to isolate chromatin-bound proteins. Cells were transfected with the indicated siRNAs where specified, treated with the appropriate compounds, and harvested by centrifugation. Cell pellets were washed once with ice-cold phosphate-buffered saline (PBS) and resuspended in Solution 1 (10 mM HEPES, pH 7.9, 10 mM KCl, 1.5 mM MgCl₂, 0.34 M sucrose, 1 mM DTT, and protease and phosphatase inhibitor cocktails). Triton X-100 was added to a final concentration of 0.1%, and samples were incubated on ice for 5 minutes to permeabilize the plasma membrane. Nuclei were collected by centrifugation at 1,300 × *g* for 5 minutes at 4°C, and the resulting supernatant was retained as the soluble cellular fraction. The nuclear pellet was washed once with Solution 1 and subsequently extracted in Solution 2 (3 mM EDTA, 0.2 mM EGTA, 1 mM DTT, and protease and phosphatase inhibitor cocktails) for 30 minutes on ice. Following centrifugation at 1,300 × *g* for 5 minutes, the chromatin-enriched pellet was washed once with Solution 2 and resuspended in SDS lysis buffer containing 50 mM Tris-HCl (pH 6.8), 100 mM NaCl, 1.7% SDS, and 7% glycerol. Samples were sonicated to shear genomic DNA and reduce viscosity prior to protein quantification. Equal amounts of protein were mixed with sample loading buffer, denatured as appropriate for the target protein, and analyzed by SDS-PAGE followed by immunoblotting.

### DNA fiber assay

DNA fiber combing was performed to evaluate replication fork stability following replication stress. HeLa cells were transfected with the indicated siRNAs. 72 hours after transfection, cells were sequentially pulse-labeled with 25 μM CldU for 30 minutes followed by 250 μM IdU for an additional 30 minutes, with a PBS wash between labeling steps. Cells were then exposed to 4 mM HU for 4.5 hours to induce replication fork stalling. Following treatment, cells were harvested, counted, and processed for DNA fiber combing using the FiberComb® system (Genomic Vision) according to the manufacturer’s instructions. Briefly, cells were embedded in low-melting-point agarose plugs and incubated overnight with proteinase K to digest cellular proteins. Agarose plugs were extensively washed, digested with agarase to release genomic DNA, and loaded into FiberComb reservoirs. DNA fibers were mechanically combed onto silanized coverslips using the FiberComb instrument. Incorporated CldU and IdU were detected by immunofluorescence as described for DNA fiber assays. Coverslips were imaged using a Leica Stellaris8 confocal microscope, and replication tract lengths were quantified using ImageJ software. A minimum of 100 individual DNA fibers were analyzed for each experimental condition. For measurements of DNA synthesis during prolonged replication stress, U2OS cells were labeled with CldU for 30 min and then incubated with IdU in the presence of 2 mM HU for 18 h. Scoring was restricted to dual-labeled conditions. IdU tract lengths were measured in micrometers.

### MMEJ reporter assay

MMEJ activity was quantified using a previously described lentiviral MMEJ reporter system (Fleury et al., 2023; Ortega et al., 2026). U2OS cells were transduced with the pLenti-Puro_MMEJ_rep reporter construct (gifted by Nausica Arnoult) and selected with puromycin to generate stable reporter cell lines. Cells were seeded into 12-well plates 24 hours before transfection at a density expected to reach approximately 80–90% confluence the following day. To induce DNA double-strand breaks within the reporter construct, cells were transfected with I-SceI–T2A–BFP plasmids using Lipofectamine 3000 (Invitrogen, Cat. No. L3000015) according to the manufacturer’s instructions. Each transfection contained 1 μg plasmid DNA, 2 μL P3000 reagent, and 2 μL Lipofectamine 3000. 16 hours after transfection, cells were replated at a 1:3 dilution into six-well plates. Seventy-two hours after transfection, cells were harvested and analyzed by flow cytometry using BD FACSymphony A3. Successfully transfected cells were identified by BFP expression following I-SceI transfection. MMEJ repair efficiency was determined by quantifying the percentage of mCherry-positive cells within the BFP-positive populations.

### Cell cycle synchronization by double thymidine block

Cells were synchronized at the G1/S transition using a double thymidine block. Briefly, cells were incubated in culture medium supplemented with 2 mM of thymidine for 18 hours. Following the initial block, cells were washed three times with phosphate-buffered saline (PBS) and released into fresh thymidine-free medium for 8 hours to allow cell cycle progression. A second thymidine block was performed by incubating cells in medium containing 2 mM thymidine for 16 h. Synchronized cells were subsequently washed three times with PBS and released into fresh culture medium to allow progression through S phase. After two hours, cells were collected and analyzed.

### Native BrdU assay for ssDNA detection

Detection of exposed single-stranded DNA was performed using a native BrdU immunostaining assay adapted from our previous work (Adeyemi et al., 2021). Cells were seeded at low density on glass coverslips and cultured in medium supplemented with 10 μM BrdU for 36 hours to label genomic DNA over approximately two cell cycles. Following BrdU incorporation, the labeling medium was replaced with fresh culture medium, and cells were incubated overnight before exposure to the indicated concentrations of HU (0, 0.5, or 1 mM) for 6 hours. Cells were rinsed with phosphate-buffered saline (PBS) and fixed in PFA for 15 minutes. Following blocking with 3% bovine serum albumin (BSA) in PBS for 1 h, coverslips were incubated overnight with a rat monoclonal anti-BrdU antibody (1:200; Abcam, ab6326). Samples were washed and incubated with an Alexa Fluor 488-conjugated secondary antibody for 1 hour at room temperature. Coverslips were subsequently washed with PBS and mounted onto glass slides using DAPI-containing mounting medium. Nuclear BrdU fluorescence was measured to determine the relative abundance of ssDNA.

### Quantification of 53BP1 nuclear bodies and γH2AX enrichment

Large 53BP1 nuclear bodies were quantified from maximum-intensity projections of immunofluorescence Z-stacks using a custom Fiji macro. Nuclei were segmented using DAPI staining, Otsu thresholding, and watershed segmentation, with edge-associated nuclei and nuclei smaller than 65 μm² excluded. Large 53BP1 nuclear bodies were identified based on previously described morphological characteristics (Harrigan et al., 2011; Lukas et al., 2011). Candidate bodies were required to have a projected area of 1.77–12 μm², circularity ≥0.60, nuclear overlap ≥90%, and mean 53BP1 fluorescence intensity ≥2.5-fold above the surrounding candidate-excluded nucleoplasm.

γH2AX enrichment was calculated by dividing the mean γH2AX fluorescence intensity within each accepted 53BP1 nuclear body by the mean γH2AX intensity of the surrounding nucleoplasm following exclusion of all accepted nuclear bodies. Fluorescence intensities were measured from unprocessed maximum-intensity projections. Bodies exhibiting ≥1.25-fold γH2AX enrichment were classified as γH2AX-enriched. Nucleoplasmic reference regions were required to comprise at least 50% of the nuclear area and exhibit positive mean fluorescence intensity. The total number of 53BP1 nuclear bodies, number and percentage of γH2AX-enriched bodies, and maximum γH2AX enrichment per nucleus were recorded. Nuclei without qualifying nuclear bodies were included in nuclear body count analyses but excluded from enrichment analyses.

### Neutral comet assay

DNA double-strand breaks were assessed using the CometAssay Kit (R&D Systems, 4250-050-K) according to the manufacturer’s instructions. Briefly, following 1mM HU treatment, cells were collected, washed, and resuspended in ice-cold phosphate-buffered saline (PBS). A 10 μL aliquot of the cell suspension was combined with 100 μL of molten agarose, and 50 μL of the resulting mixture was applied to a microscope slide. Following agarose solidification at 4°C, slides were incubated in lysis solution for 1 hour at 4°C and subsequently equilibrated in neutral electrophoresis buffer for 30 minutes. Electrophoresis was performed for 75 minutes to facilitate the migration of fragmented DNA. Slides were then incubated in DNA precipitation solution for 30 minutes, followed by immersion in 70% ethanol for an additional 30 minutes. After air-drying, DNA was visualized by staining with SYBR Gold (Invitrogen, S11494). Comet images were acquired using the TissueFAXS imaging system (TissueGnostics) and manually quantified using ImageJ.

### Quantification and Statistical Analysis

Statistical analyses were performed using GraphPad Prism 11 (GraphPad Software). Unless otherwise indicated, summary data are presented as the mean ± SEM of three independent experiments. Differences were considered significant at P < 0.05. Where indicated, independent siRNAs, knockout clones and additional cell lines were used to assess the reproducibility of the observed phenotypes. Individual points on bar graphs represent replicate measurements. In scatter plots, each point represents the observation defined in the corresponding legend. Significance is indicated by *P < 0.05, **P < 0.01, ***P < 0.001 and ****P < 0.0001. ns, not significant (P ≥ 0.05).

## Acknowledgements

We thank all the members of the Adeyemi laboratory for advice and helpful discussions. We thank Dr. Moldovan, Dr. Jimenez-Sainz, Dr. Verma and Dr. Arnoult for reagents.

## Author Contributions

Conceptualization: R.O.A. Methodology: J.J., H.T., C.U., K.A.C., R.O.A. Investigation: J.J., H.T., C.U., K.A.C., Visualization: J.J., H.T., C.U., K.A.C., Supervision: R.O.A. Writing—original draft: J.J., R.O.A. Writing—review & editing: J.J., R.O.A.

## Data and Materials Availability

All data needed to evaluate the conclusions in the paper are present in the paper and/or the Supplementary Materials. Materials resulting from the findings of this study are available from the corresponding author upon request.

## SUPPLEMENTAL FIGURE LEGENDS

**Figure S1.**
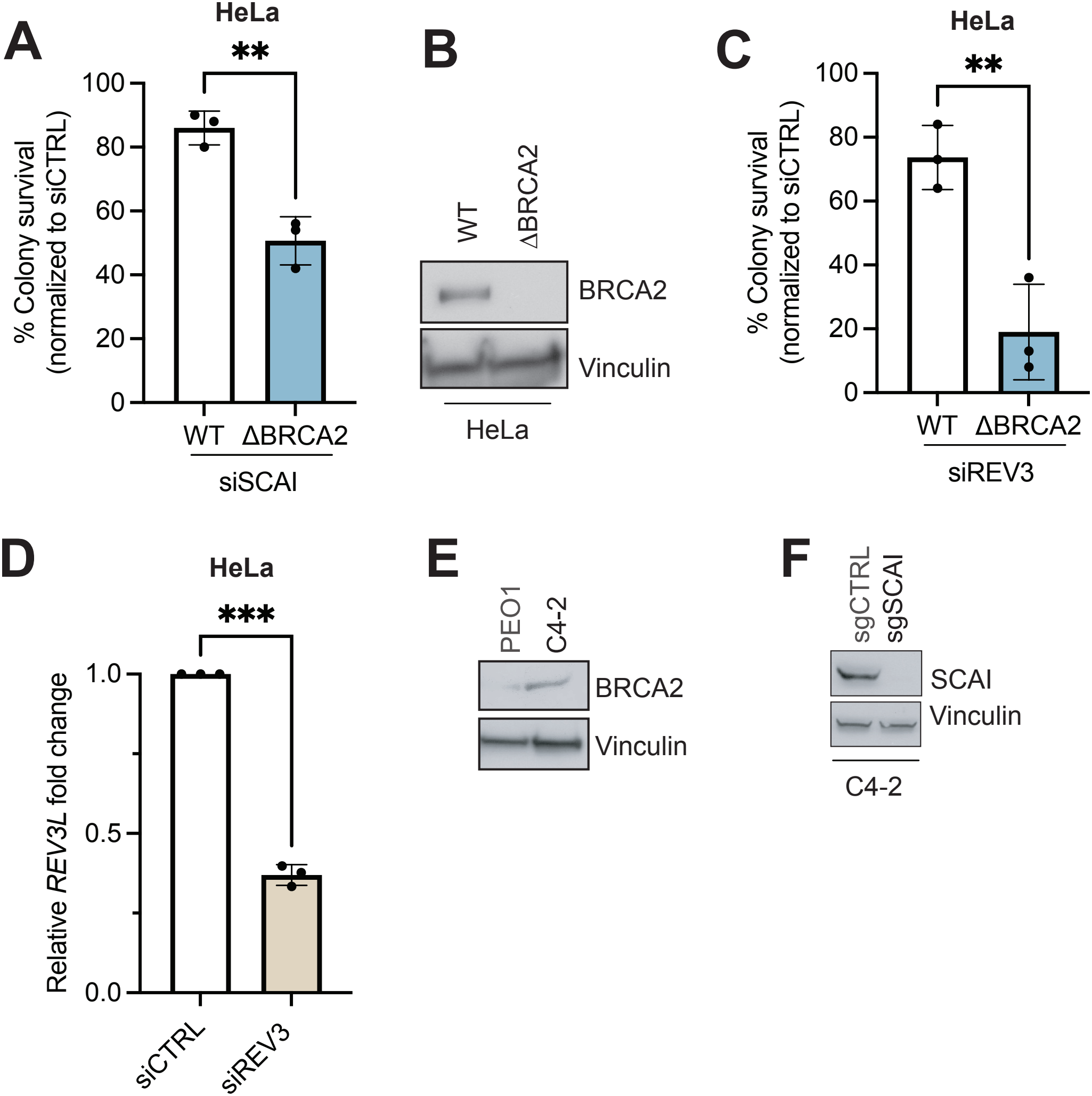
Validation of the survival dependency between SCAI and BRCA2 in additional cell lines. Related to Fig. 1. **A**) Quantification of colony survival after depletion of SCAI in WT and BRCA2-null HeLa cells. **B**) Western blot confirming BRCA2 KO in HeLa cells. **C**) Quantification of colony survival after siRNA knockdown of REV3 in WT and BRCA2-null HeLa cells. **D**) RT-qPCR quantification of *REV3L* mRNA levels in control and REV3 knockdown in HeLa cells. mRNA levels were normalized to cells treated with siCTRL. **E**) Representative western blot of BRCA2 expression in C4-2 and PEO1 cells. **F**) Representative western blot of SCAI knockout in C4-2 cells. Welch’s t-test. For all graphs, ns p>0.05, * p<0.05, **p<0.01, *** p<0.001, **** p<0.0001.

**Figure S2.**
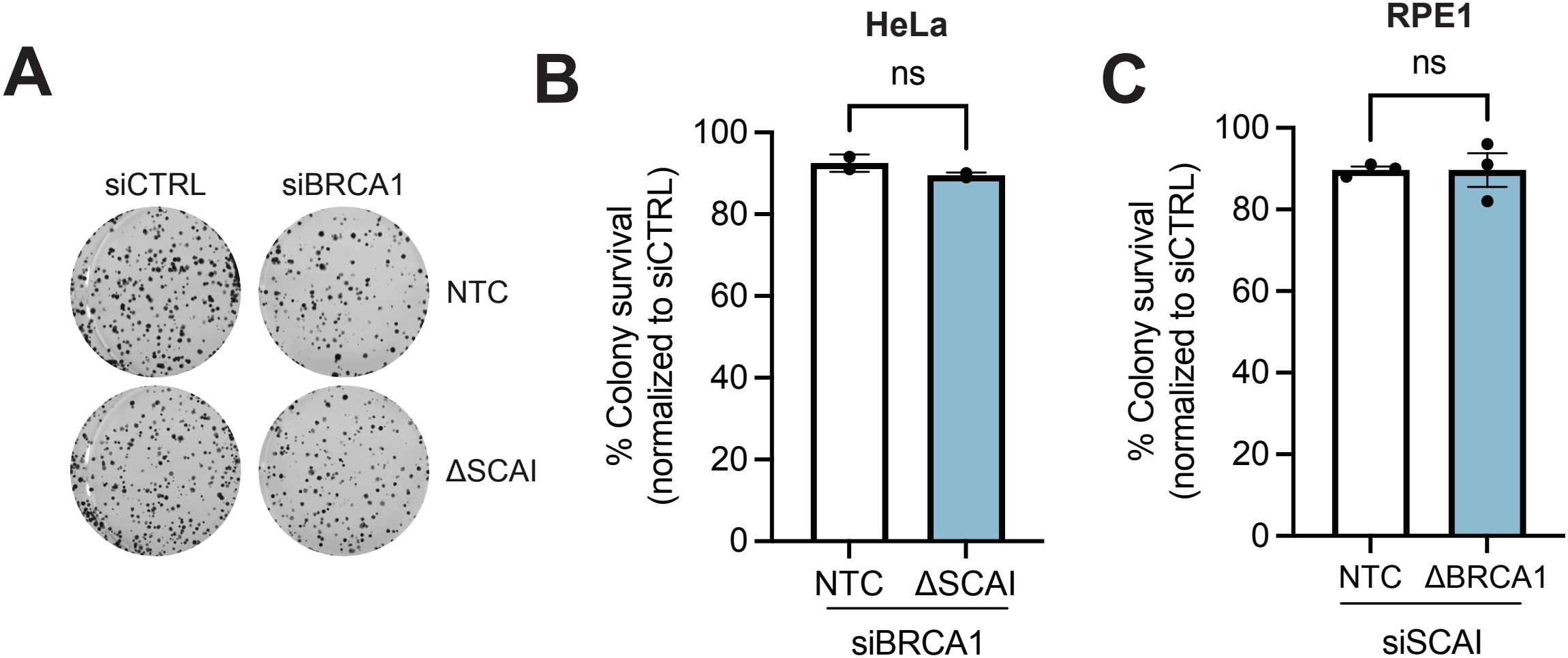
Clonogenic survival following combined SCAI and BRCA1 loss. Related to Fig. 2. **A**) Representative colonies in BRCA1 knockdown HeLa cells. **B**) Quantification of the data from experiments in (A). **C**) Quantification of colony survival after siRNA knockdown of SCAI in control and BRCA1-null RPE1 cells. Welch’s t-test. For all graphs, ns p>0.05, * p<0.05, **p<0.01, *** p<0.001, **** p<0.0001.

**Figure S3.**
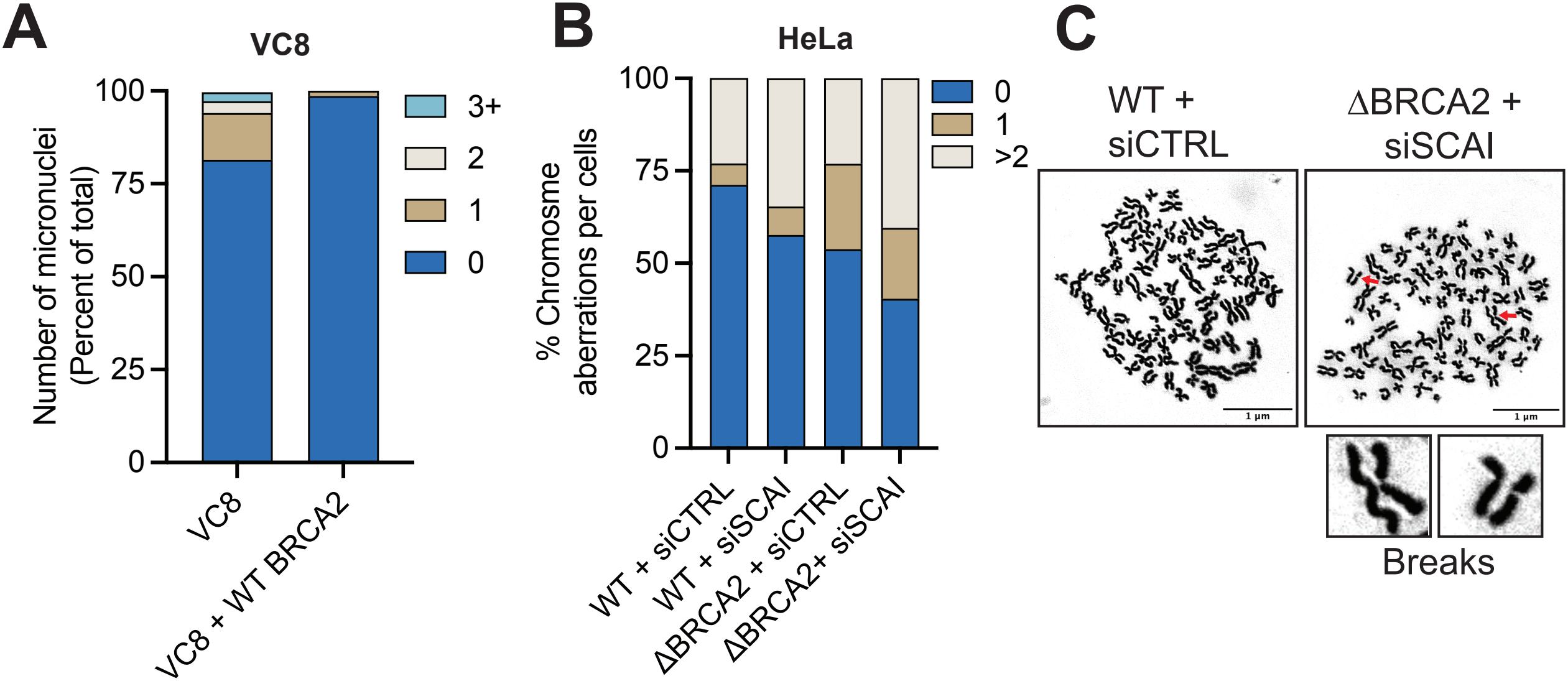
Micronuclei and chromosome aberrations in V-C8 and HeLa cells. Related to Fig. 3. **A**) Number of micronuclei in parental VC8 and parental cells complemented with WT BRCA2. **B**) Chromosomal aberrations (breaks and radials) from metaphase spreads in SCAI-depleted HeLa cells. **C**) Representative metaphase spread from experiments performed in (B).

**Figure S4.**
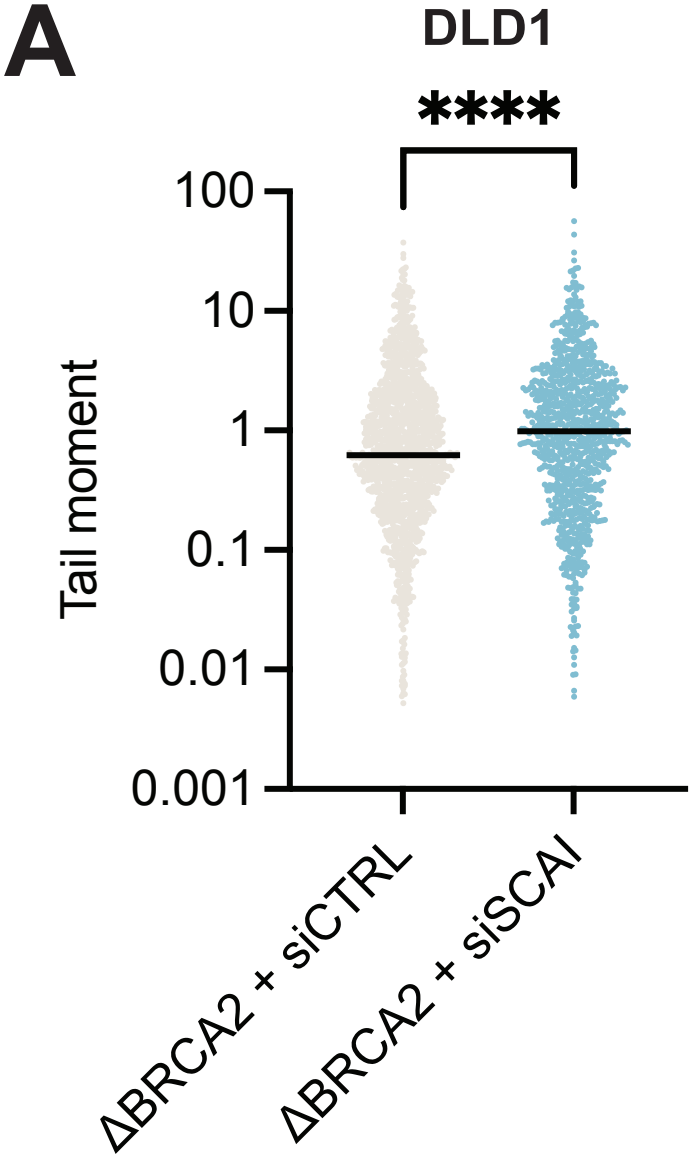
Increased breaks in DLD1 cells upon BRCA2 and SCAI loss. Related to Fig. 4. **A**) DNA damage was assessed by neutral comet assay in BRCA2 KO DLD1 cells transfected with control or SCAI siRNA. Each data point represents an individual comet. Kruskal-Wallis test. For all graphs, ns p>0.05, * p<0.05, **p<0.01, *** p<0.001, **** p<0.0001.

**Figure S5.**
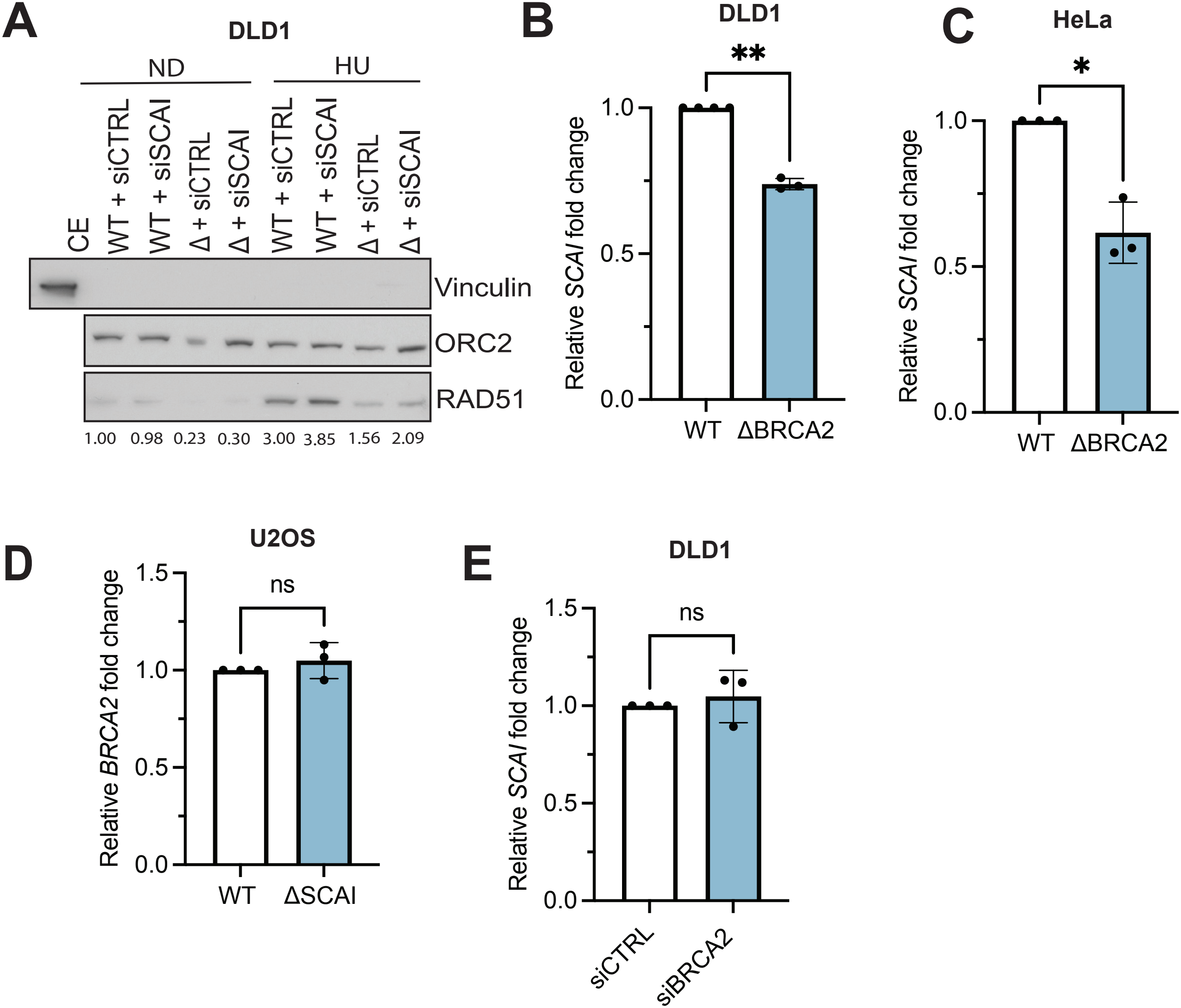
Chromatin-associated RAD51 and transcript levels following loss of BRCA2 or SCAI. Related to Fig. 5. **A**) Representative western blot showing recruitment of RAD51 to chromatin in no drug (ND) and hydroxyurea (HU) treatment conditions from a chromatin fractionation (CF) experiment in WT and BRCA2 KO DLD1 cells. RAD51 protein levels were quantified and normalized to WT cells treated with control siRNA with ND treatment. **B & C**) RT-qPCR analysis of *SCAI* mRNA in WT and BRCA2 KO DLD1 (B) and HeLa (C) cells. **D**) *BRCA2* mRNA levels in WT and SCAI KO U2OS cells. **E**) *SCAI* mRNA levels in WT DLD1 cells transfected with control or BRCA2 siRNA. Welch’s t-test. For all graphs, ns p>0.05, * p<0.05, **p<0.01, *** p<0.001, **** p<0.0001.

**Figure S6.**
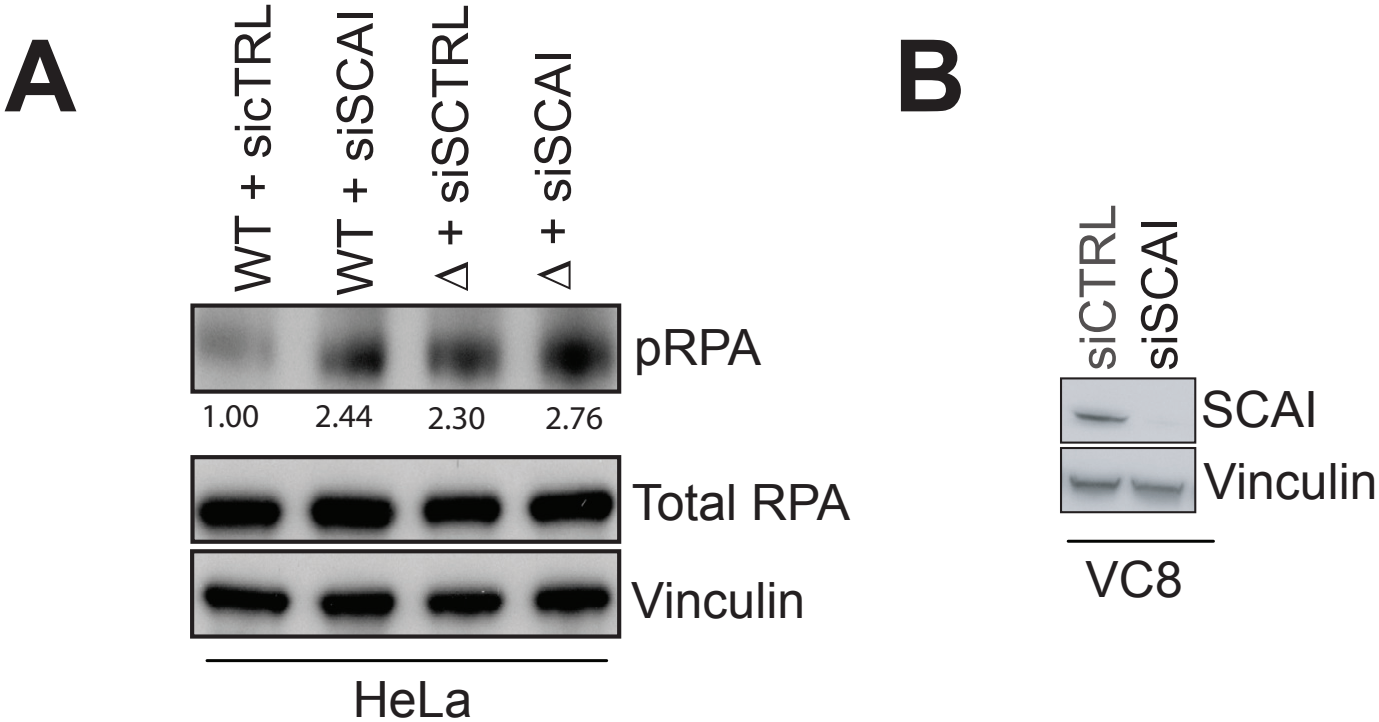
RPA phosphorylation in HeLa cells and SCAI depletion in V-C8 cells. Related to Fig. 6. **A**) Representative image of pRPA protein levels in SCAI-depleted WT and BRCA2 KO HeLa cells. Cells were arrested in S-phase using 2mM of thymidine. pRPA protein levels were normalized to WT cells treated with control siRNA. **B**) Western blot showing SCAI knockdown in VC8 cells.

**Figure S7.**
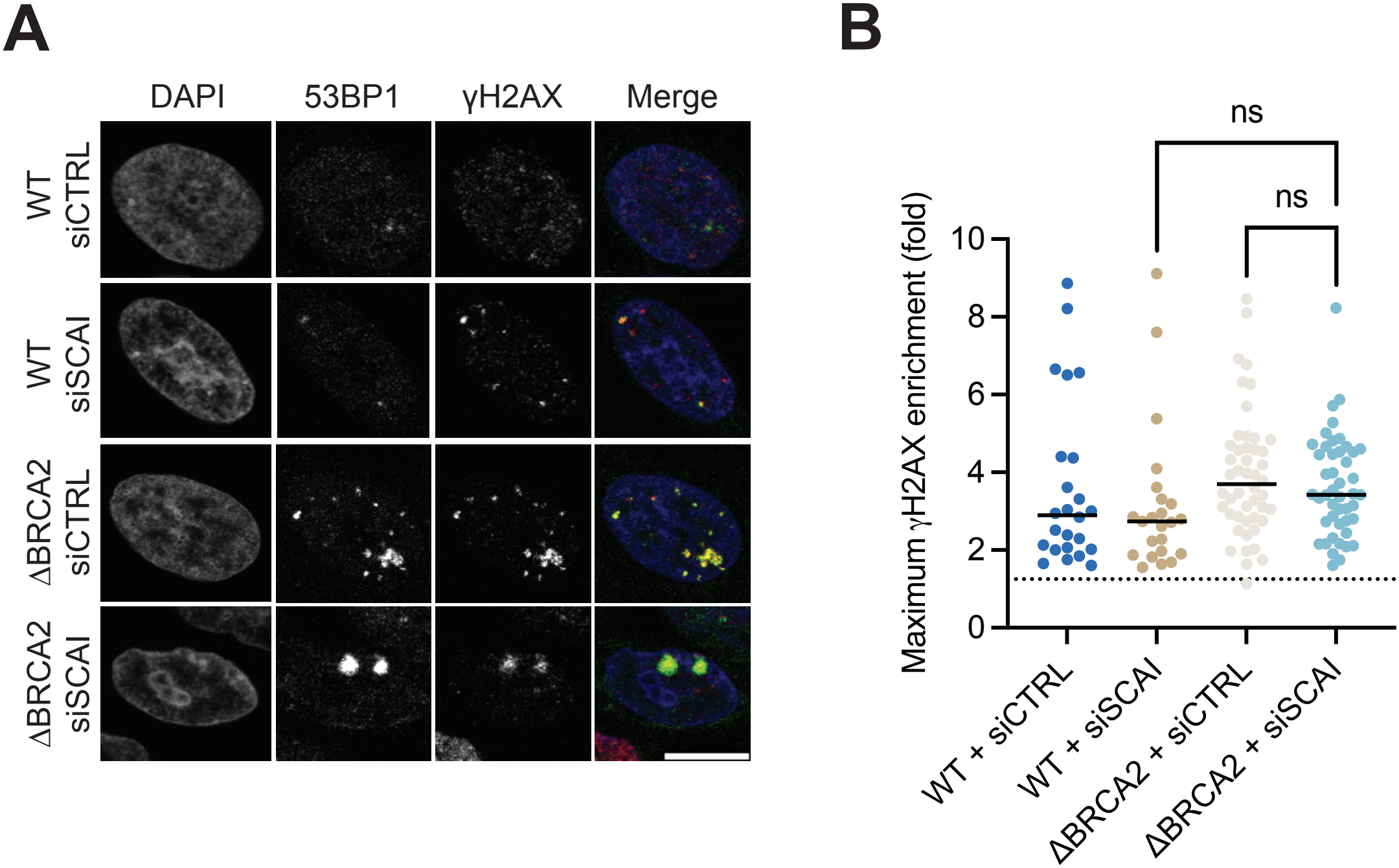
γH2AX enrichment within 53BP1 nuclear bodies. Related to Fig. 7. **A**) Representative immunofluorescence image of 53BP1 nuclear bodies and γH2AX in DLD1 cells. Cells were treated with the indicated siRNA for 48 hours followed by treatment with 5mM of hydroxyurea for 4 hours. Cells were washed and plated in drug free medium and allowed to recover for 36 hours then fixed and immunostained. **B**) Quantification of maximum γH2AX enrichment within 53BP1 nuclear bodies in WT and BRCA2-deficient DLD1 cells following SCAI depletion. Enrichment was calculated as the ratio of mean γH2AX fluorescence intensity within each nuclear body to that of the surrounding body-excluded nucleoplasm. Each dot represents the maximum enrichment per nucleus. Horizontal bars indicate medians, and the dotted line indicates the 1.25-fold enrichment threshold. Nuclei without qualifying nuclear bodies or valid enrichment measurements were excluded.

